# Dissemination of CagA-specific CD8^+^ T cells from the stomach to the gut mucosa promotes *H. pylori*-associated colorectal carcinogenesis

**DOI:** 10.64898/2026.12.03.768610

**Authors:** Veronika Engelsberger, Maximilian RA Koch, Leon Hafner, Nicole Heiduk, Leonard Simeth, Anna Ralser, Boyang Huang, Ruolan Gong, Anja Kuner, Alexandra Bauche, Anna Hochholzer, Martin Skerhut, Monika Hammel, Michael Vieth, Bärbel Stecher, Dirk H. Busch, Raquel Mejías-Luque, Markus Gerhard

**Affiliations:** Institute for Medical Microbiology, Immunology and Hygiene, TUM School of Medicine and Health, Technical University of Munich, 81675 Munich, Germany; Kinderklinik München Schwabing, TUM University Hospital, Department of Pediatrics, School of Medicine and Health, Technical University of Munich, 80804 Munich, Germany; Data Science in Systems Biology, TUM School of Life Sciences, Technical University of Munich, 85354 Freising, Germany; Department of Pediatric Gastroenterology, Shanghai Children’s Medical Center, School of Medicine, Shanghai Jiao Tong University, 200127 Shanghai, China; Gladstone - UCSF Institute of Genomic Immunology, San Francisco, CA 94158, USA; Institute of Pathology, Klinikum Bayreuth, Friedrich-Alexander-Universität Erlangen-Nürnberg, 95445 Bayreuth, Germany; Chair of Intestinal Microbiome, TUM School of Life Sciences, Technical University of Munich, 85354 Freising, Germany; German Center for Infection Research (DZIF), Munich Partner Site, 81675 Munich, Germany

**Keywords:** *Helicobacter pylori*, CagA, colorectal cancer, CD8+ T cells, T cell homing, tissue resident memory T cells, antigen-specific T cells, mucosal immunology, host-microbe interaction

## Abstract

*Helicobacter pylori* (*Hp*) infection is the leading infectious cause of gastric cancer and also increases colorectal cancer (CRC) risk, yet how a stomach-restricted pathogen promotes tumors in a distant organ is unknown. Here, we show in CRC-prone mice that *Hp*-mediated intestinal tumorigenesis is largely dependent on CagA. Gastric infection elicits an oligoclonal CagA-specific CD8^+^ T cell response that disseminates to the gut in a microbiota-independent manner, where these clones persist even after antibiotic eradication. Simultaneously, non-CagA-specific CD8^+^ T cells with a pro-inflammatory effector signature accumulated, disrupting epithelial homeostasis. Depleting CD8^+^ T cells normalized these changes, including tumor burden, and blocking α4β7-mediated homing early during infection reduced CagA-specific T cell infiltration, epithelial alterations, and tumor burden. Human colon biopsies showed the same CagA-associated immune and epithelial alterations. Thus, a localized infection in the stomach imprints antigen-specific CD8^+^ T cell populations that disseminate to a distant mucosa, where they initiate pro-tumorigenic inflammation.

## INTRODUCTION

*Helicobacter pylori* (*Hp*) is the most common bacterial infection worldwide and causes the majority of gastric cancers^1,2^. *Hp* possesses several virulence factors important for long-term colonization of the gastric mucosa^3,4^. Among these, the cytotoxin-associated gene A (CagA) is of particular interest, as it is the only known bacterial effector protein that aberrantly drives pro-oncogenic pathways inside gastric epithelial cells after its translocation into the cytosol via the *cag* type IV secretion system^5,6^. Consequently, the CagA status highly affects the risk for gastric cancer development^7–9^. Previously, we identified CagA as a target of CD8^+^ T cells that infiltrate the gastric mucosa shortly after *Hp* colonization and are characterized by a tissue-resident memory (TRM) phenotype^10^. These CagA-specific CD8^+^ TRM cells mediate pathogen control and even confer full protection from *Hp* reinfection^11^. CD4^+^ T cells become more prevalent at later stages of the infection^10^. This response is characterized by Th1 and Th17 cells^12,13^, as well as Treg cells that limit the host’s effector responses, thereby enabling *Hp* to establish a lifelong infection of the gastric mucosa^14–16^. Chronic gastritis can ultimately progress to gastric adenocarcinoma, making *Hp* a Group 1 carcinogen^17^.

Importantly, gastric *Hp* infection manifests in numerous extragastric diseases, including colorectal cancer (CRC)^18–20^. Epidemiological studies report odds ratios (ORs) of 1.4 to 2.0 for *Hp*-infected individuals^21–26^. Recently, Mülder et al. reported that globally, 18% of CRC cases — approximately 340,000 cases per year — were attributable to *Hp* infection^27^. While antibiotic eradication lowers gastric cancer risk, the benefit of preventing CRC remains unclear^27^. CRC is the third most common cancer and the second leading cause of cancer-related death^28^, and numbers are projected to increase even more in the next decades^29^. It is a multifactorial disease of the intestinal epithelium, arising from the interplay of genetic mutations, dysregulated immune responses, loss of tissue integrity, and disrupted host-microbiota interactions^30–33^. Our previous study identified *Hp*-induced alterations in gut homeostasis that led to increased intestinal and colonic tumorigenesis in mouse models. These alterations included pro-inflammatory immune signatures, impaired epithelial homeostasis, and changes in the gut microbiota^34^. Nevertheless, the mechanisms by which the gastric pathogen drives carcinogenic inflammation in distant organs remain unclear.

Because a limited number of epidemiological studies have specifically associated CagA+ *Hp* infection with CRC development^35–38^, and because CagA delivery profoundly shapes the gastric mucosal response^10,11^, we hypothesized that this oncoprotein may also be a decisive factor in *Hp*-mediated colonic carcinogenesis.

To address the question of whether, and, if so, by what mechanism, CagA drives CRC, we leveraged flow cytometry, immunohistochemistry, and single-cell RNA/TCR sequencing (scRNA/TCR-seq). We identified a CagA-dependent pro-inflammatory immune response in the gut, accompanied by the dissemination of CagA-specific CD8^+^ T cells into the intestinal mucosa. CagA-specific CD8^+^ T cells persisted after antibiotic clearance of *Hp*, while the overall pro-inflammatory phenotype reversed. Critically, both antibody-mediated depletion and functional blocking of inflammation-induced CD8^+^ T cell infiltration in the gut epithelium established that the CagA-driven CD8^+^ T cell response is mediating *Hp*-induced CRC.

## RESULTS

### *Hp*-driven intestinal carcinogenesis largely depends on CagA and is associated with CD8^+^ T cell infiltration

To assess the contribution of CagA to *Hp*-induced intestinal carcinogenesis, we infected specific-pathogen-free (SPF) *Apc*^+/1638N^ mice with the CagA-proficient *Hp* strain PMSS1 or the isogenic CagA-deficient strain (PMSS1Δ*cagA*) for 24 weeks (Figure 1A). *Apc*^+/1638N^ mice reflect the classical adenoma-carcinoma sequence of CRC^39,40^, making them prone to spontaneous intestinal tumor formation predominantly in the proximal small intestine.

**Figure 1.**
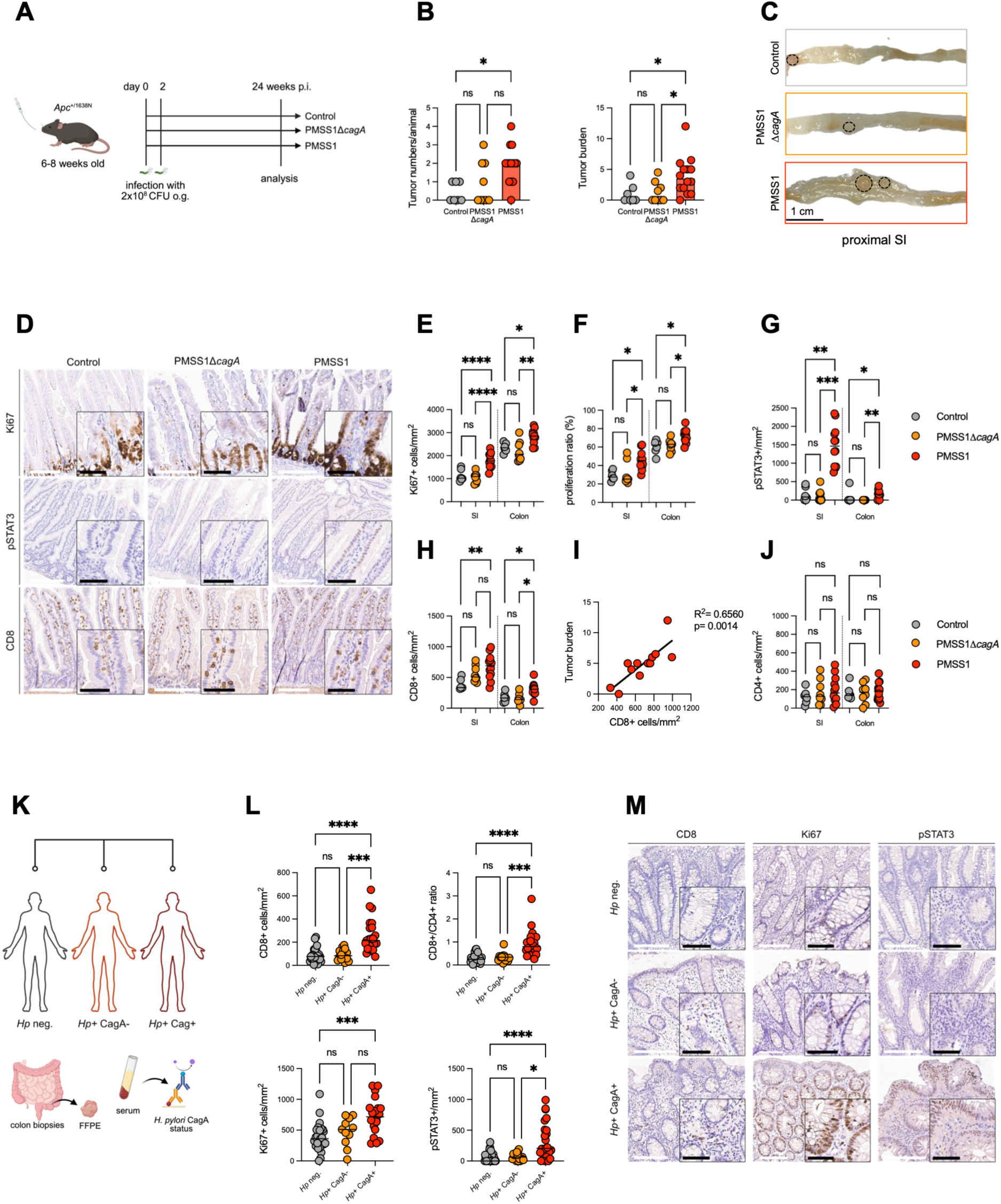
*Hp* infection induces intestinal inflammation and carcinogenesis largely dependent on CagA. (A) Setup. Six- to eight-week-old *Apc*^+/1638N^ mice received 2 × 10^8^ CFU *Hp* PMSS1 or PMSS1Δ*cagA* by oral gavage on days 0 and 2. All panels show control, PMSS1-, and PMSS1Δ*cagA*-infected groups at 24 weeks post-infection (p.i.). (B) Tumor number and tumor burden (sum of tumor sizes per mouse, mm) in the small intestine (SI). (C) Representative proximal SI; tumors circled. (D) Representative immunohistochemistry (IHC) for Ki67, pSTAT3, and CD8 in the SI, with boxed regions at higher magnification. Scale bars: white, 200 µm; black, 60 µm. (E-H) Quantification in SI and colonic epithelium of Ki67+ cells per mm^2^ (E), Ki67+ proliferation index (%, proliferation zone length to total villus or crypt length, F), pSTAT3+ cells per mm^2^ (G), and CD8^+^ cells per mm^2^ (H). (I) Linear regression of CD8^+^ T cell infiltration vs. tumor burden in the SI of PMSS1-infected mice (n = 7; R^2^ = 0.6560, *p* = 0.0014). (J) CD4^+^ cells per mm^2^ in SI and colonic epithelium. (K) Human cohort. Formalin-fixed, paraffin-embedded (FFPE) colon biopsies stratified by serology and gastric histology: *Hp* negative (*Hp* neg.), *Hp* positive/CagA negative (*Hp*+ CagA-), *Hp* positive/CagA positive (*Hp*+ CagA+). (L) CD8^+^ cells, CD8^+^/CD4^+^ ratio, Ki67+ cells, and pSTAT3+ cells per mm^2^ in human colonic epithelium. (M) Representative IHC for CD8, Ki67, and pSTAT3 in human colon, with boxed regions at higher magnification. Scale bars: white, 200 µm; black, 80 µm. Symbols, individual mouse or patient; bars, median. One-way ANOVA with Tukey’s test (E); Kruskal-Wallis with Dunn’s test (B, F-H, J, L). \**p* < 0.05, \*\**p* < 0.01, \*\*\**p* < 0.001, \*\*\*\**p* < 0.0001, ns, not significant *p* > 0.05. n = 6–12 mice per group from 4 independent experiments. n = 17–34 patients per group.

Only PMSS1 infection increased tumor numbers and tumor burden, whereas PMSS1Δ*cagA*-infected mice were indistinguishable from uninfected controls (Figures 1B and 1C), despite higher colonization levels (Figure S1A). Furthermore, both the intestinal and colonic epithelium of almost exclusively PMSS1-infected mice showed increased proliferation (Figures 1D-1F) and displayed active STAT3 signaling, which is associated with altered intestinal homeostasis^41,42^(Figures 1D and 1G), suggesting that CagA contributes to a pro-carcinogenic environment. Importantly, CagA-dependent tumorigenesis was accompanied by CD8^+^ T cell infiltration in the intestinal and colonic epithelium (Figures 1D and 1H), and the extent of this infiltration correlated with tumor burden (Figure 1I). While CD4^+^ T cell densities remained unaffected (Figure 1J), Th17-polarized subsets increased in PMSS1-infected mice (Figures S1B-D). *Hp*-infected wild-type (WT, *Apc*^+/+^) littermates showed similar bacterial burden (Figure S1A), T cell infiltration (Figures S1D and S1H-S1J), and epithelial alterations (Figures S1D and S1E-S1G), excluding any effect of the *Apc* mutation beyond increased tumor development. In addition, higher CD8^+^ T cell counts, as well as increased proliferation and epithelial STAT3 signaling, were detected in colonic biopsies from CagA-positive (CagA+), but not from CagA-negative (CagA-) *Hp*-infected patients (Figures 1K-1M), corroborating the murine findings.

### *Hp* infection disrupts intestinal barrier and microbiota homeostasis independently of CagA

Additional alterations induced by *Hp* infection, as previously reported ^34^, occurred independently of CagA status; regulatory T cells were reduced in *Apc*^+/1638N^ mice (Tregs; CD4^+^ FoxP3^+^ T cells, Figure 2A and 2B) and goblet cells in both WT and *Apc*^+/1638N^ mice (GCs; identified by PAS staining, Figure 2C-2E), indicating disrupted barrier homeostasis. Furthermore, intestinal microbiota composition shifted independently of CagA in both the mucosa-associated (SI tissue; Figure 2F) and luminal compartment (intestinal contents, int. cont.; Figure 2G), as measured by Bray-Curtis dissimilarity. Similarly, α-diversity, measured by Shannon Entropy, was reduced in both infection groups relative to naïve mice, in both compartments and genotypes (Figures 2H and 2I).

**Figure 2.**
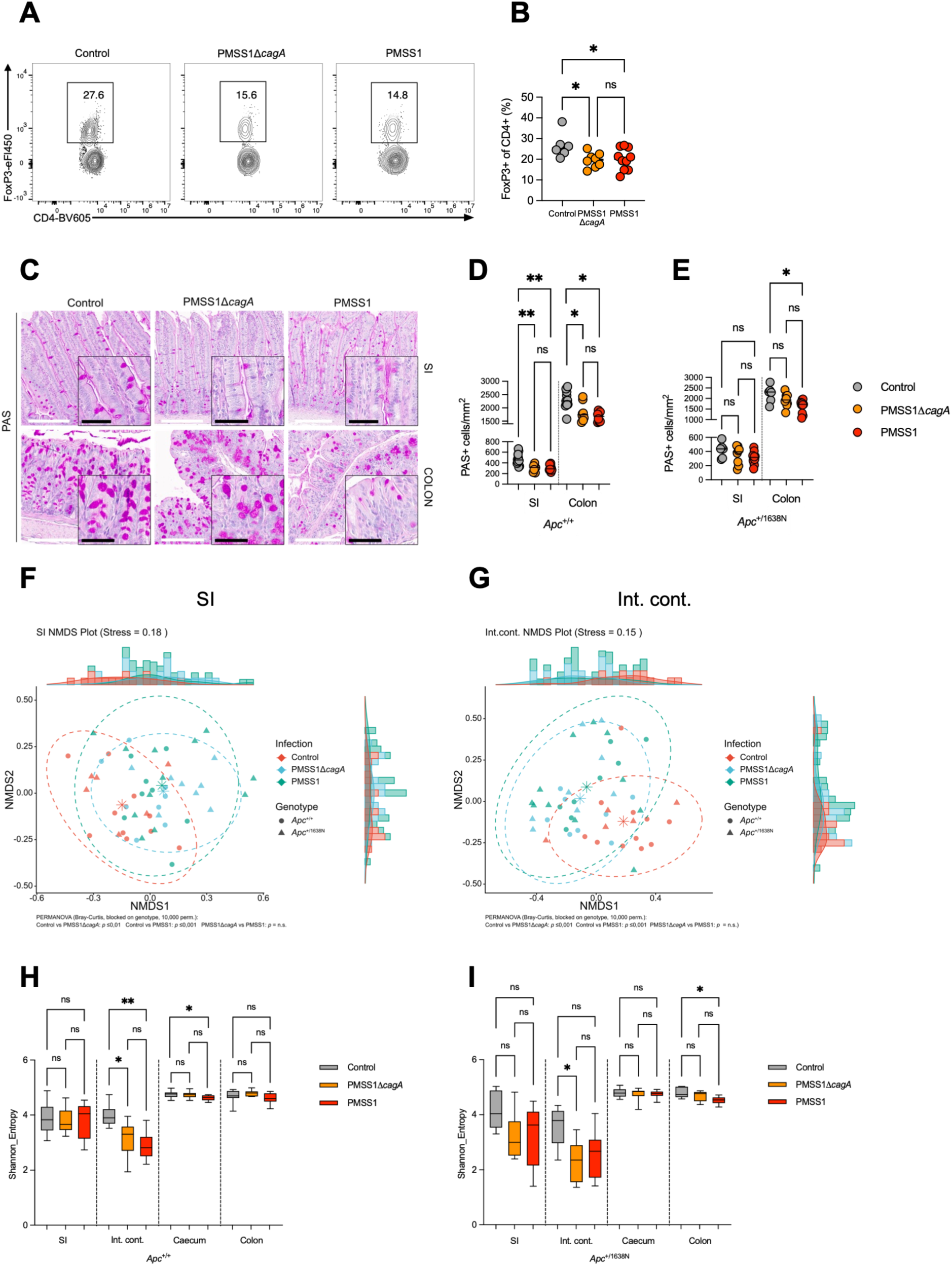
*Hp* infection disrupts intestinal epithelial barrier integrity and microbiota homeostasis independent of CagA. (A and B) Representative plots (A) and frequency among CD4^+^ T cells (B) of FoxP3^+^ cells in the lamina propria (LP) of the SI. (C) Representative periodic acid-Schiff (PAS) staining of SI and colon, with boxed regions at higher magnification. Scale bars: white, 200 µm; black, 60 µm. (D and E) PAS+ cells per mm^2^ in SI and colonic epithelium of *Apc*^+/+^ (D) and *Apc*^+/1638N^ (E) mice. (F and G) β-diversity of SI tissue-adherent microbiota (F) and intestinal contents (G), shown by non-metric multidimensional scaling (NMDS) of Bray-Curtis dissimilarities (*Apc*^+/+^ and *Apc*^+/1638N^ combined). Each symbol represents one mouse; large asterisks indicate group centroids. Stress = 0.18 (F) and 0.15 (G). (H and I) α-diversity (Shannon entropy) in SI tissue and intestinal contents of *Apc*^+/+^ (H) and *Apc*^+/1638N^ (I) mice. Box plots show the median (line), interquartile range (IQR; box), and minimum and maximum (whiskers). Mice were analyzed at 24 weeks p.i. in control, PMSS1- and PMSS1Δ*cagA*-infected groups; *Apc*^+/1638N^ mice unless indicated otherwise. Symbols, individual mouse or patient; bars, median. One-way ANOVA with Tukey’s test (B, D) or by Kruskal-Wallis with Dunn’s (E, H, I). \**p* < 0.05, \*\**p* < 0.01, \*\*\**p* < 0.001, \*\*\*\**p* < 0.0001. ns, not significant, *p* > 0.05. n = 6–12 mice per group from 4 independent experiments.

These findings demonstrate that the pro-tumorigenic effect of *Hp* infection depends largely on CagA and is linked to inflammatory changes in the CD8^+^ T cell compartment rather than to global alterations of the intestinal microbiota.

### CagA-specific CD8^+^ T cell clones dominating the gastric mucosa also populate the gut

That the CD8^+^ T cell infiltrate was the parameter most strongly associated with CagA-mediated intestinal tumorigenesis suggests a possible connection to the gastric T cell response (Figures S2A and S2B) — the site of infection, where CagA-specific CD8^+^ T cells dictate the CagA-induced mucosal changes^10,11^. We therefore performed scRNA/TCR-seq on T cells sorted from the stomach, SI, colon, Peyer’s patches (PP), and mesenteric lymph nodes (MLN) of 12-week PMSS1-infected WT mice (Figure S2C). Uniform Manifold Approximation and Projection (UMAP) separated different cell clusters by organ of origin (Figure 3A) and T cell identity (Figure 3B). Leiden clustering (Figure S2D) and informed gene expression analysis (Figure S2E) allowed manual annotation of compartmentalized T cell populations (Figure 3C and S2F). Projecting the clone size onto the UMAP revealed massively expanded clonotypes primarily within the TRM cluster (Figure 3D), which also showed high clonality (Figure 3E). A single CD8^+^ T cell clone occupied 37-71 % of the entire gastric T cell population (72-96 % of the CD8^+^ T cells, Figure 3F). As uninfected mice harbor few gastric CD8^+^ T cells, this oligoclonal infiltration likely reflects the previously described CagA-specific CD8^+^ T cell infiltrate^10^. Remarkably, these highly expanded CD8^+^ T cell clones (defined as comprising ≥ 5 % of all gastric CD8^+^ T cells, with one to two such clones per mouse) were also found in the SI and colon of all mice (Figure 3G), where they likewise ranked among the largest clones (Figure 3H). In the secondary lymphatic organs (SLO), PP and MLN, they were detected only at low frequencies despite enrichment for antigen-experienced subsets during sorting, arguing against gut accumulation as the sole consequence of systemic trafficking after clonal expansion. In the gut, super-clones exhibited TCR-signaling-associated gene expression comparable to that of other gut T cells but significantly lower than that of their gastric counterparts, consistent with the absence of cognate CagA antigen (Figure 3I), and a UMAP restricted to super-clones revealed a distinct gene expression profile among gut-residing cells (Figure S2G).

**Figure 3.**
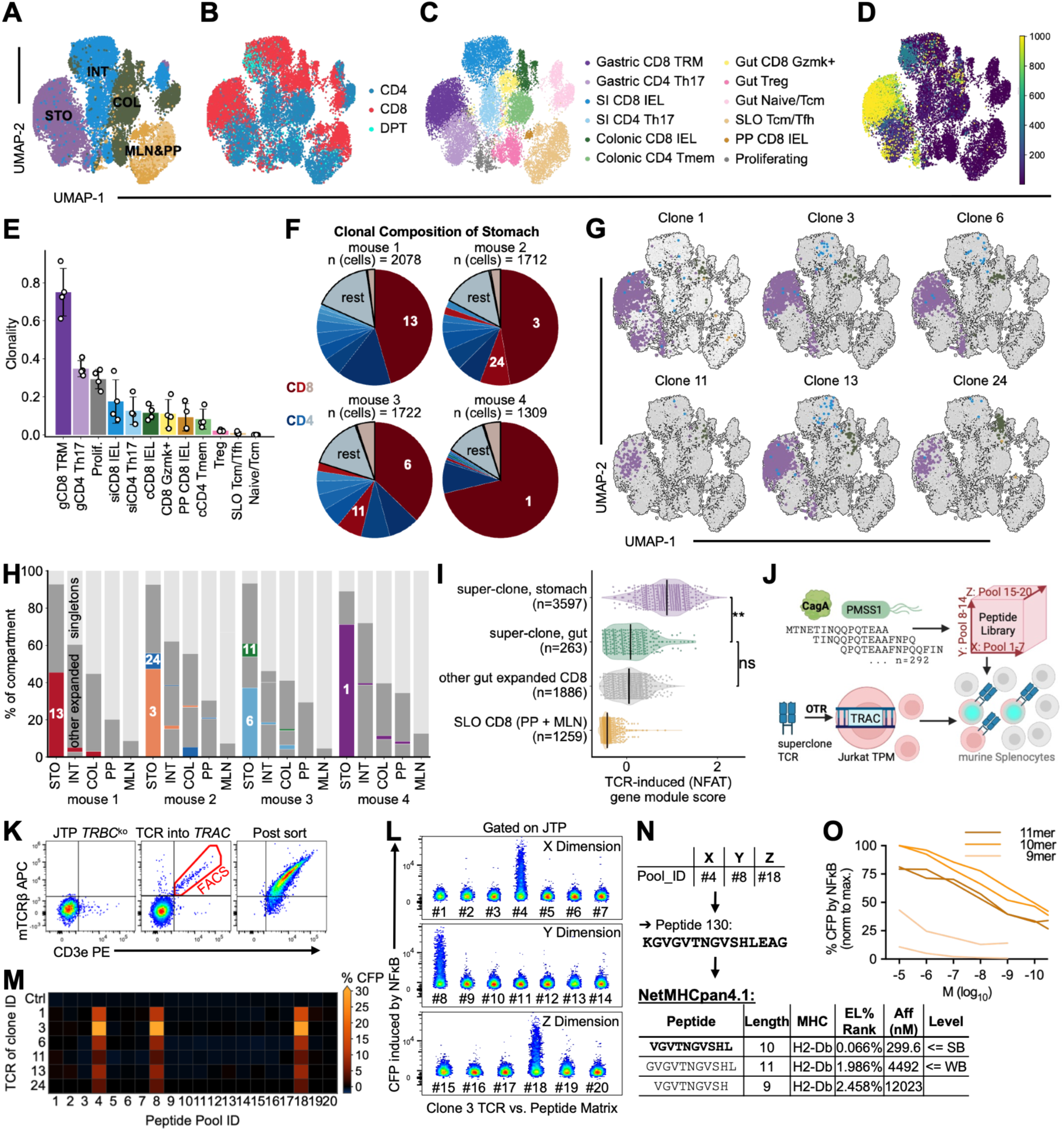
CagA-specific CD8^+^ T cell clones dominating the gastric mucosa also populate the gut. (A-D) Uniform Manifold Approximation and Projection (UMAP) of 19,184 T cells sorted from the gastrointestinal tract (GI tract) and associated secondary lymphatic organs (SLO) of four PMSS1-infected C57BL/6 mice, colored by organ of origin (A), T cell identity (B), cluster annotation (C), and clone size (D). (E) Clonality (1 − Shannon entropy normalized to the number of clones) per annotated T cell subset. Means ± SD; dot, individual mice. (F) Gastric T cells of each mouse shown as one pie chart; sectors, one of the 10 largest clones or all remaining clones. Numbers, clone ID (super-clones only). (G) Cells of the indicated super-clones projected on the UMAP, colored by organ. (H) Percentage of cells per organ and mouse belonging to a super-clone (colors), other expanded clones (dark gray), or singletons (light gray). (I) TCR-induced gene module score (genes downstream of *NFAT*) of super-clones in the stomach compared to super-clones in the gut compared to the other expanded gut and SLO CD8^+^ T cells. Violins, all cells of a group, dots, random subsample of ≤400 cells, black line, median. Paired t-test on per-mouse medians (n = 4 mice); \*\**p* ≤ 0.01, ns, not significant *p*> 0.05. (J) Experimental setup to identify the CagA-epitope. Super-clone TCRs were re-expressed in Jurkat triple reporter (JTP) cells by CRISPR-Cas9-mediated orthotopic TCR replacement (OTR) and challenged with CagA-derived peptides in 20 pools arranged as a three-dimensional matrix. (K) Representative flow cytometry of TCR-complex (CD3ε) and transgenic TCR (murine β-constant chain, mTRB) expression in JTP cells after *TRBC1/2* knock-out (left), 5 days post OTR (knock-in into TRAC), and after expansion of single-cell-sorted transgenic-positive JTP cells (right). (L) CFP expression (reporter of TCR-induced NFκB activation) in JTP cells expressing super-clone mTCRβ 3 after overnight stimulation with murine splenocytes and the indicated peptide pool. (M) Heatmap of CFP expression normalized to DMSO control in JTP cells expressing one of the six super-clone-derived TCRs or a control TCR from a resting SLO CD8^+^ T cell clone (Ctrl). (N) Matrix deconvolution of the three pools recognized by all six TCRs identified a single 15-mer peptide; *in silico* prediction yielded three H2-D^b^-restricted epitope candidates. (O) CFP-reactivity (normalized to the maximum per TCR) toward the three candidates at the indicated peptide concentrations. Each line, one TCR. In (L)-(O), values are medians of technical duplicates, representative of two independent experiments.

To test CagA specificity, each super-clone TCR was introduced into murine CD8αβ-expressing Jurkat triple parameter reporter (JTP) cells by orthotopic TCR replacement^43,44^ and the engineered lines were single-cell-sorted to clonal purity (Figure 3J and 3K, see Method Details). JTP cell lines were challenged with splenocytes loaded with a library of 292 15-mer peptides spanning the entire PMSS1 CagA protein, pooled according to a three-dimensional matrix so that a single stimulating peptide could be identified from 20 conditions. All six super-clone TCRs responded to the same three pools, corresponding to peptide 130 (Figure 3L and 3M). NetMHCpan 4.1 predicted three H2-D^b^ ligands within this 15-mer (Figure 3N), and stimulation with the synthetic candidates identified the 10-mer VGVTNGVSHL, positioned at residue 519 in domain II of CagA, as the epitope recognized by the super-clones (Figure 3O).

In summary, scRNA/TCR-seq combined with TCR epitope mapping revealed that *Hp* induces a robust expansion of CagA-specific T cell clones that not only traffic to the infection site but also disperse throughout the entire intestinal tract, providing a possible link to the altered inflammatory changes that underlie intestinal carcinogenesis.

### CagA-specific CD8^+^ T cells disseminate to the gut early after *Hp* infection

CagA+ *Hp*-induced intestinal CD8^+^ T cell infiltration correlated with tumor burden, and our initial scRNA/TCR-seq experiment revealed dissemination of CagA-specific CD8^+^ T cell clones to the gut mucosa. We therefore hypothesized that this ectopic infiltration is linked to intestinal inflammation. To resolve the spatiotemporal kinetics of the CagA-induced T cell response, mice were infected with PMSS1 for 4, 12, or 24 weeks, with a parallel PMSS1Δ*cagA* group and an uninfected control at week 12. At the 12- and 24-week time points, we further included a group that received *Hp* eradication 4 weeks after PMSS1 infection. From CagA-challenged mice, we additionally profiled T cells from the blood, spleen, gastric (GLN) lymph nodes, MLN, and PP (Figure 4A) to survey the major immune niches. A three-dimensional hashtag-conjugated antibody matrix was used to resolve up to 27 organ-group combinations (Table S1), yielding almost 48,000 cells after quality control.

**Figure 4.**
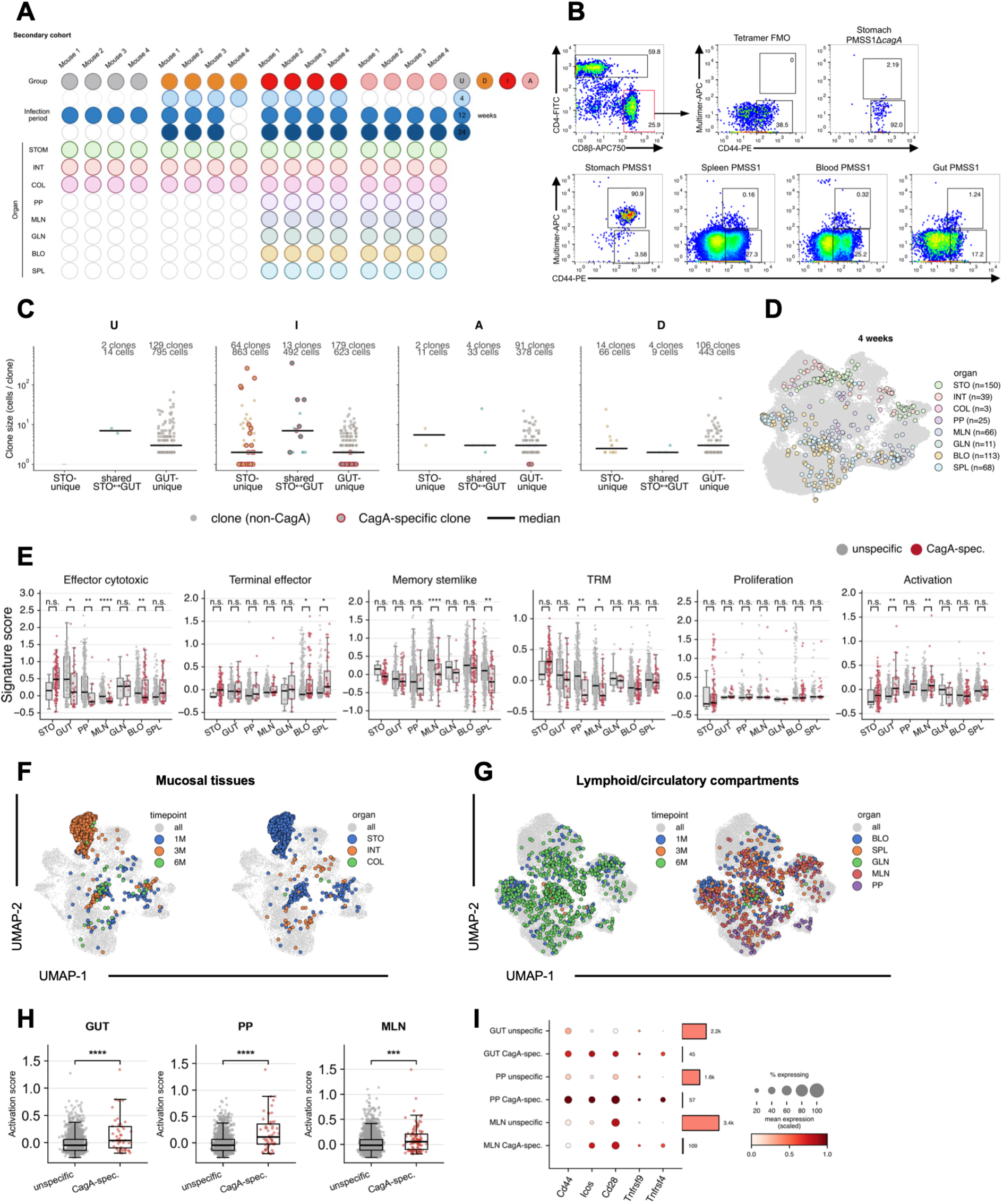
CagA-specific CD8^+^ T cells are clonally shared between the stomach and the gut and adopt an activated effector phenotype. (A) Setup of the second scRNA/TCR-seq cohort. C57BL/6 mice received 2 × 10^8^ CFU *Hp* by oral gavage on days 0 and 2 and were profiled at 4, 12, and 24 weeks p.i. Groups: U, uninfected; D, PMSS1Δ*cagA*; I, PMSS1; A, PMSS1 plus antibiotic (ABX) treatment for 7 days at 4 weeks p.i. Profiled organs are indicated. (B) Representative sorting strategy for CD8β^+^ CD44^high^ pMHC multimer^+^ cells. (C) TCR-based clonal analysis of CD8^+^ T cells from the stomach (STO) and gut (GUT; SI and colon combined) across time points, shown per group. Cells from all mice of a group were pooled. Only expanded clones (≥ 2 cells) and CagA-specific (≥ 1 CagA-specific cell) clones are shown. Each dot represents one clonotype, positioned by its compartment distribution (STO-unique, shared (STO↔GUT), or GUT-unique), with clone size on a logarithmic y-axis. CagA-specific clones are outlined in red. Bars, median clone size. Clone and cell numbers are given above each column. (D) UMAP visualization of all profiled cells, with CagA-specific CD8^+^ T cells at 4 weeks p.i. highlighted and colored by compartment; cell numbers per compartment are given in the legend. (E) Effector cytotoxic, terminal effector, memory stem-like, tissue-resident memory (TRM), proliferation, and activation signatures in CagA-specific (red) versus non-CagA-specific (gray) CD8^+^ T cells at 4 weeks p.i., in STO, GUT, PP, MLN, GLN, BLO, and SPL. (F and G) UMAP of CD8^+^ T cells from the mucosal tissues (STO, INT, COL; F) and circulatory and lymphoid compartments (BLO, SPL, GLN, MLN, PP; G), with CagA-specific cells highlighted on a gray background of all cells and colored by time point (left) or organ of origin (right). Embeddings were computed per subset. H) Activation signature score in CagA-specific versus non-CagA-specific CD8^+^ T cells of PMSS1-infected mice (groups I and A) in GUT, PP, and MLN, pooled across time points. (I) Dot plot of activation-associated genes in the same comparison and compartments. Dot size, fraction of expressing cells; color intensity, mean expression scaled per gene (row maximum = 1); bar plots, total cell number per group. Values are log-normalized counts. Activation scores were computed from *Cd44*, *Icos*, *Cd28*, *Tnfr*sf9, and *Tnfrsf14* with scanpy.tl.score_genes. In (E) and (H), each dot represents one cell and box plots show the median and IQR (whiskers 1.5× the IQR); within each compartment, CagA-specific and non-CagA-specific cells were compared by two-sided Mann-Whitney U test with Benjamini-Hochberg correction. \**p* < 0.05, \*\**p* < 0.01, \*\*\**p* < 0.001, \*\*\*\**p* < 0.0001; ns, not significant, *p* > 0.05. n = 3–4 mice per group and time point.

We sorted antigen-experienced CD44^high^ CD8^+^ and CD4^+^ T cells across all conditions (see Figure S3A for the full sorting strategy) and incorporated the multimerized H2-D^b^:VGVTNGVSHL to directly identify CagA-specific CD8^+^ T cells at 4 and 24 weeks. Most gastric CD8^+^ T cells induced by 4 weeks of PMSS1 infection were specific for this epitope; CD8^+^ T cells of the same specificity circulated (0.16% in spleen, 0.32% in blood) and were enriched in intestinal and colonic tissue (1.24%) (Figure 4B). Importantly, uninfected and PMSS1Δ*cagA*-infected mice lacked CagA-specific TCRs completely and showed no (uninfected) or only minimal (PMSS1Δ*cagA*) clonal expansion in the stomach, as well as only limited clonal overlap between the upper and lower GI tract. In contrast, PMSS1 infection induced a substantial fraction of expanded clonotypes in the GI tract (64 clones comprising 863 cells confined to the stomach, 179 clones comprising 623 cells confined to the gut) and a high clonal overlap between the stomach and gut (13 clones shared across both compartments, comprising 492 cells in total), about half of which were CagA-specific. Critically, after short-term infection and eradication, the number of expanded clonotypes and shared TCRs between the stomach and the gut was markedly reduced (Figure 4C). CagA-specific TCRs were identified in all sites and compartments as early as 4 weeks p.i. (Figure 4D)., Dependent on the compartment of origin, the transcriptomic signatures of the corresponding CD8^+^ T cells differed from those of pMHC multimer^-^ CD8^+^ T cells (Figure 4E and Figure S3B). The clearest changes were a consistently elevated terminal effector signature, most strongly in the BLO and SPL, together with a reciprocal reduction in the memory stemlike signature, and an elevated activation signature confined to the mucosal and gut-associated lymphoid tissues (PPs and MLNs). Other signatures diverged little: the effector cytotoxic signature was largely confined to the stomach, the TRM signature was increased selectively in the stomach, and proliferative genes remained unchanged throughout.

Projecting the entire CagA-specific T cell population onto UMAPs resolved by time point and organ visualized a robust abundance of CagA-specific CD8^+^ T cells in all organs at the 12- and 24-week time points (Figure 4F and 4G). Furthermore, higher activation scores (*Cd44*, *Icos*, *Cd28*, *Tnfrsf9*, *Tnfrsf14*) discriminated CagA-specific from pMHC multimer^-^ CD8^+^ T cells in the gut, MLNs, and PPs (Figure 4H and 4I). Profiling of tissue-homing markers on pMHC multimer^+^ cells revealed that CagA-specific CD8^+^ T cells acquire, in addition to the α4β7 (*Itga4/Itgb7)* integrin, compartment-specific homing signatures, which links their gastric imprinting to dissemination toward the intestine (Figure S3C). Together, these findings suggest that infiltration of the transcriptionally distinct and activated CagA-specific CD8^+^ T cell population in the gut following *Hp* infection is an early and durable event in the CagA-associated intestinal tumorigenesis cascade.

### Dissemination of CagA-specific CD8^+^ T cells is associated with transcriptional reprogramming of non-CagA-specific CD8^+^ T cells in the gut

Because CagA-specific CD8^+^ T cells were detectable in intestinal and colonic tissues as early as 4 weeks p.i., we asked whether their presence shaped the transcriptomic phenotype of the non-CagA-specific CD8^+^ T cell infiltrate. We therefore subset all T cells from the SI and colon across all groups and time points and annotated cell clusters after unsupervised Leiden clustering (Figure 5A). Focusing on CD8^+^ T cells, we found that at 24 weeks p.i. — the time point at which tumor development was assessed in *Apc*-mutant mice — PMSS1-infected mice were dominated by effector cytotoxic CD8^+^ T cells, with a small fraction of innate-like/NK-like and recently activated cells. In contrast, the largest cluster in PMSS1Δ*cagA*-infected mice consisted of resting/central memory T cells (TCM), while the ABX group showed an intermediate composition (Figure 5B).

**Figure 5.**
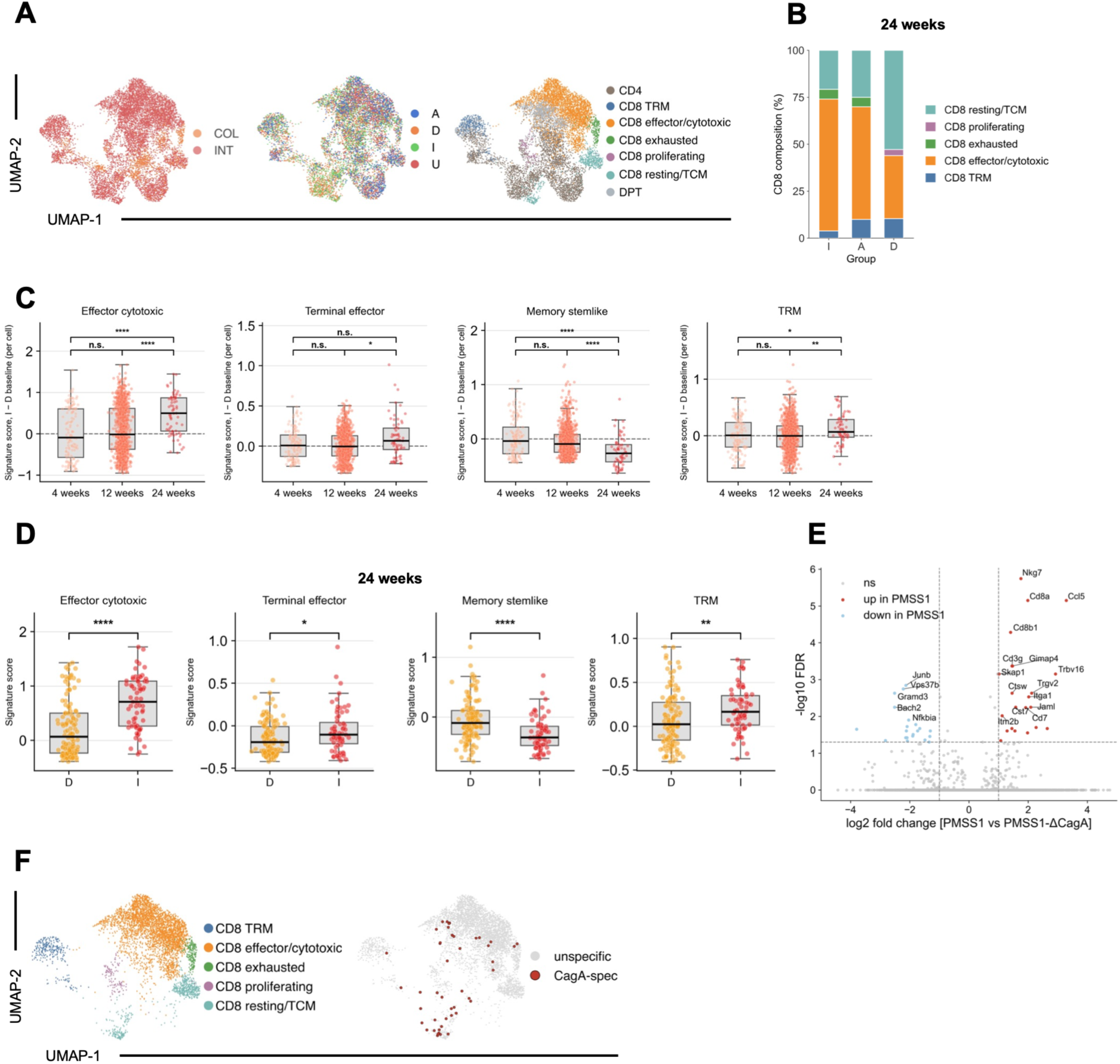
Transcriptomic analysis of CagA-dependent programming of intestinal CD8^+^ T cells. (A) UMAP of GUT T cells, colored by compartment (INT, COL), group (U, I, A, D), and cell type annotation. (B) Relative composition of CD8^+^ T cell subtypes in the GUT at 24 weeks p.i. for groups I, A, and D, as a percentage of all CD8^+^ T cells per group. (C) Effector cytotoxic, terminal effector, memory stem-like, and TRM signature scores in GUT CD8^+^ T cells of group I at 4, 12, and 24 weeks p.i. To account for the batch structure of time point sampling, each group I cell is expressed relative to the mean score of group D cells at the same time point (I−D baseline; dashed line, control baseline). Dots are colored by time point. Kruskal-Wallis test with pairwise Mann-Whitney U post hoc tests. (D) The same signatures at 24 weeks p.i., comparing groups I and D by two-sided Mann-Whitney U test, corrected across signatures. (E) Volcano plot of differentially expressed genes in GUT CD8^+^ T cells at 24 weeks p.i. (I versus D; two-sided Wilcoxon rank-sum test). Genes enriched in PMSS1-infected mice are red, those enriched in PMSS1Δ*cagA*-infected mice blue (|log₂ fold change| ≥ 1 and false discovery rate [FDR] ≤ 0.05; dashed lines); non-significant genes are gray. The 20 significant genes with the lowest FDR are labeled. (F) GUT CD8^+^ T cells shown separately: subtypes colored as in (A) (left), and the same embedding with CagA-specific cells highlighted in red and non-CagA-specific cells in gray (right). CagA-specific cells were excluded from (C)-(E). Signature scores were computed with scanpy.tl.score_genes on log-normalized expression, and all *p*-values were adjusted by the Benjamini-Hochberg procedure. Each dot represents one cell; box plots show the median and IQR with whiskers extending to 1.5× the IQR. \**p* < 0.05, \*\**p* < 0.01, \*\*\**p* < 0.001, \*\*\*\**p* < 0.0001; ns, not significant, *p* > 0.05. n = 3–4 mice per group and time point.

To assess how early CagA-specific CD8^+^ T cell infiltration shapes the broader gut CD8^+^ T cell compartment over time, we scored gene signatures in gut CD8^+^ T cells excluding pMHC multimer^+^ cells from PMSS1-infected mice (Figure 5C). Major CD8^+^ T cell reprogramming, characterized by effector cytotoxic and terminal effector TRM profile and loss of the homeostatic memory stemlike program, occurred between 12 and 24 weeks after infection. At 24 weeks, gut CD8^+^ T cells excluding cells from PMSS1- versus PMSS1Δ*cagA*-infected mice exhibited distinct transcriptional profiles. PMSS1 infection was associated with significantly higher effector cytotoxic, terminal effector, and TRM programs (Figure 5D and S4F). Consistently, differential gene expression analysis revealed upregulation of activated, cytotoxic, and TRM-associated genes (*Nkg7*, *Ccl5*, *Gimap4*, *Itgae* and *Jaml*) and downregulation of stem-like or central memory -associated genes (*Ccr7*, *Bach2* and *Zeb1*) in PMSS1-infected mice (Figure 5E). Lastly, projected onto the gut CD8^+^ UMAP, CagA-specific cells split between the effector cytotoxic cluster and the naïve/TCM cluster (Figure 5F), showing that these antigen-specific cells span an effector-to-memory range rather than a single terminal state within the intestine, which might be consistent with their ongoing recruitment and persistence. Together, these findings indicate that CagA-specific CD8^+^ T cells home to intestinal tissue and foster a pro-inflammatory, effector cytotoxic CD8^+^ T cell milieu that may fuel carcinogenesis.

### CagA-specific CD8^+^ T cells home to the gut independently of the intestinal microbiota and persist after *Hp* eradication

To better characterize the features of CagA-specific CD8^+^ T cells in the gut, we first tested whether the homing depends on the intestinal microbiota, possibly through cross-reactivity with other bacterial antigens. We compared the CagA-specific T cell response in mice of differing microbial complexity after 12 weeks of infection (Figure 6A). CagA-specific CD8⁺ T cells were readily detectable in the SI of germ-free (GF), gnotobiotic Oligo-MM^12^ (12 defined strains), and SPF mice (Figure 6B and 6C, flow cytometry gating strategy in Figure S5A), with comparable PMSS1 colonization (Figure 6D). Their homing therefore occurs independently of the microbiota, even if specific bacteria may be required to fully exacerbate the pro-carcinogenic phenotype. We next assessed whether antibiotic eradication reverses the established intestinal alterations or leaves a durable imprint. Although eradication after short-term infection normalizes tumor development and epithelial changes^34^, transcriptomic analysis revealed persistent skewing of the above-described CagA-induced CD8^+^ T cell signature after clearance (Figure 6E and S5B). Given this imprinting persisted and the limited relevance of short-term infection to decades-long human colonization, we examined CagA-specific responses and intestinal inflammation following eradication after 24 weeks of infection (Figure 6F).

**Figure 6.**
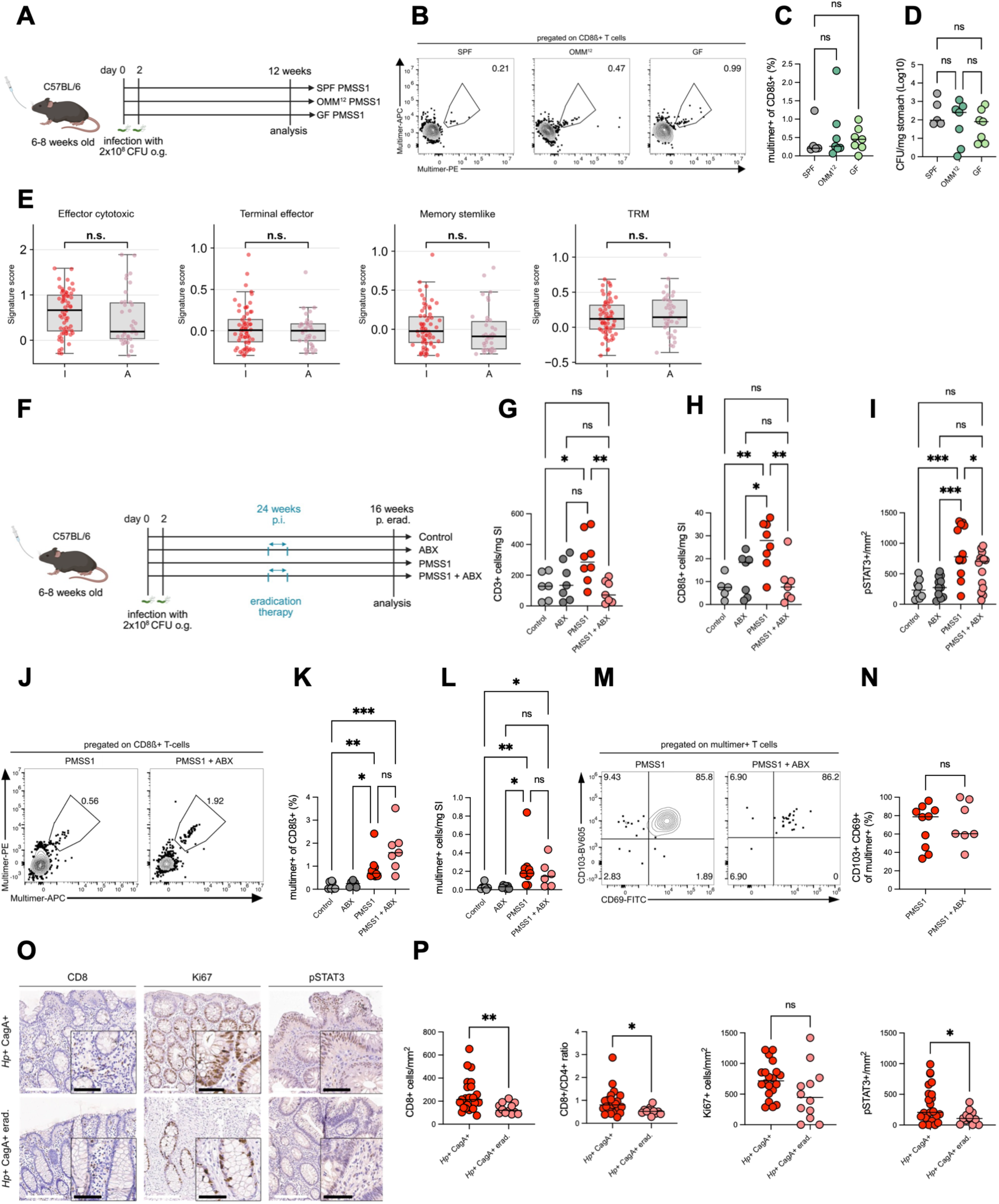
CagA-specific CD8^+^ T cells home independently of microbial signals to the intestine and persist as TRM cells after *Hp* clearance. (A) Setup. Six- to eight-week-old specific pathogen-free (SPF), Oligo-MM^12^ (OMM^12^)-colonized, and germ-free (GF) C57BL/6 mice received 2 × 10^8^ CFU *Hp* PMSS1 by oral gavage on days 0 and 2; control mice were not gavaged. Analysis at 12 weeks p.i. (B and C) Representative plots (B) and frequency among CD8β^+^ T cells (C) of pMHC multimer^+^ cells from the LP and intraepithelial (IE) compartments of the SI. (D) *Hp* PMSS1 CFU per mg stomach mass. (E) Effector cytotoxic, terminal effector, memory stem-like, and TRM signature scores in GUT CD8^+^ T cells at 24 weeks p.i., comparing groups I and A after exclusion of CagA-specific cells (two-sided Mann-Whitney U test with Benjamini-Hochberg correction across signatures). Each dot, one cell; box plots, median and IQR with whiskers extending to 1.5× the IQR. ns, not significant. (F) Setup. Six- to eight-week-old C57BL/6 mice received 2 × 10^8^ CFU *Hp* PMSS1 on days 0 and 2 (PMSS1); control and antibiotic-treated (ABX) mice were not gavaged. At 24 weeks p.i., subsets of control and PMSS1-infected mice received ABX for 7 days (ABX and PMSS1 + ABX groups). All mice were analyzed 16 weeks after eradication (p.erad.). (G-I) CD3^+^ cells (G) and CD8β^+^ cells (H) per mg SI tissue, and pSTAT3+ cells per mm^2^ SI epithelium (I), in the control, ABX, PMSS1, and PMSS1 + ABX groups at 16 weeks p.erad. (J-L) Representative plots (J), frequency among CD8β^+^ T cells (K), and number per mg SI tissue (L) of pMHC multimer^+^ cells from the combined LP and IE compartments of the SI. (M and N) Representative plots (M) and frequency among pMHC multimer^+^ CD8β^+^ T cells (N) of CD103^+^CD69^+^ cells from the SI of PMSS1 and PMSS1 + ABX mice. (O) Representative IHC for CD8, Ki67, and pSTAT3 in human colon stratified by infection and eradication status (*Hp*+ CagA+, and *Hp* CagA-positive and eradicated [*Hp*+ CagA+ erad.]), with boxed regions at higher magnification. Scale bars: white, 200 µm; black, 80 µm. (P) CD8^+^ cells, CD8^+^/CD4^+^ ratio, Ki67+ cells, and pSTAT3+ cells per mm^2^ in the human colonic epithelium of the same groups. Symbols, individual mouse or patient; bars, median. One-way ANOVA with Tukey’s test (D, G, H, and I), Kruskal-Wallis with Dunn’s test (C, K, and L), or Mann-Whitney U test (N and P). \**p* < 0.05, \*\**p* < 0.01, \*\*\**p* < 0.001; ns, not significant, *p* > 0.05. GF/OMM^12^ experiment, n = 5–6 mice per group from one experiment; eradication experiment, n = 7–14 mice per group from 2–4 independent experiments; scRNA/TCR-seq, n = 4 mice per group; n = 12–24 patients per group.

Eradication was confirmed by gastric CFU and CD3^+^ T cell infiltration (Figures S5C and S5D). The generalized inflammatory phenotype reversed, with normalization of total CD3^+^ and CD8β^+^ T cell densities (Figures 6G and 6H, and Figure S5E) and epithelial STAT3 activation in the SI (Figure 6I). Non-CagA-specific alterations, including Treg cells and PAS+ GCs, also recovered by 16 weeks post-eradication (Figures S5F and S5G).

In contrast, the CagA-specific response persisted in mucosal tissues. In the stomach, the total CD3^+^ T cell population contracted markedly, while CagA-specific CD8^+^ T cells were largely maintained and retained the TRM markers CD103 and CD69 (Figures S5H and S5I; Figures S5K and S5L). Critically, CagA-specific CD8^+^ T cells still constituted a substantial fraction of intestinal T cells after pathogen clearance, both as a frequency and in absolute numbers (Figures 6J-6L), and likewise displayed a TRM phenotype (Figures 6M and 6N). In the spleen, by contrast, their frequency was significantly reduced (Figures S5J and S5K), highlighting the tissue-specific persistence of CD8^+^ T cell responses to CagA. In our human cohort, eradicated CagA+ *Hp*-infected patients showed significantly reduced CD8^+^ T cell infiltration, a lower CD8^+^/CD4^+^ ratio, significantly lower STAT3 signaling, and fewer Ki67+ epithelial cells, the latter not significantly (Figures 6O and 6P).

Together, these findings indicate that CagA-specific CD8^+^ TRM cells persist in intestinal tissue after eradication, whereas the overall CagA-driven pro-inflammatory signature of *Hp* infection mostly reverses in both mice and humans.

### CD8^+^ T cells are indispensable for *Hp*-mediated tumorigenesis in the intestine

To establish a causal link between the CD8^+^ T cell infiltrate upon CagA+ *Hp* infection and intestinal carcinogenesis, we selectively depleted either CD8β^+^ or CD4^+^ T cells in *Apc*^+/1638N^ mice before and during infection with PMSS1, with PBS-treated infected mice as controls (Figure 7A). Treatment did not alter gastric PMSS1 colonization after 24 weeks of infection (Figure S6A). Depletion was maintained in blood and spleen and at gut mucosal sites until analysis, as confirmed by flow cytometry (Figures S6B and S6C) and IHC (Figures S6D and S6E).

**Figure 7.**
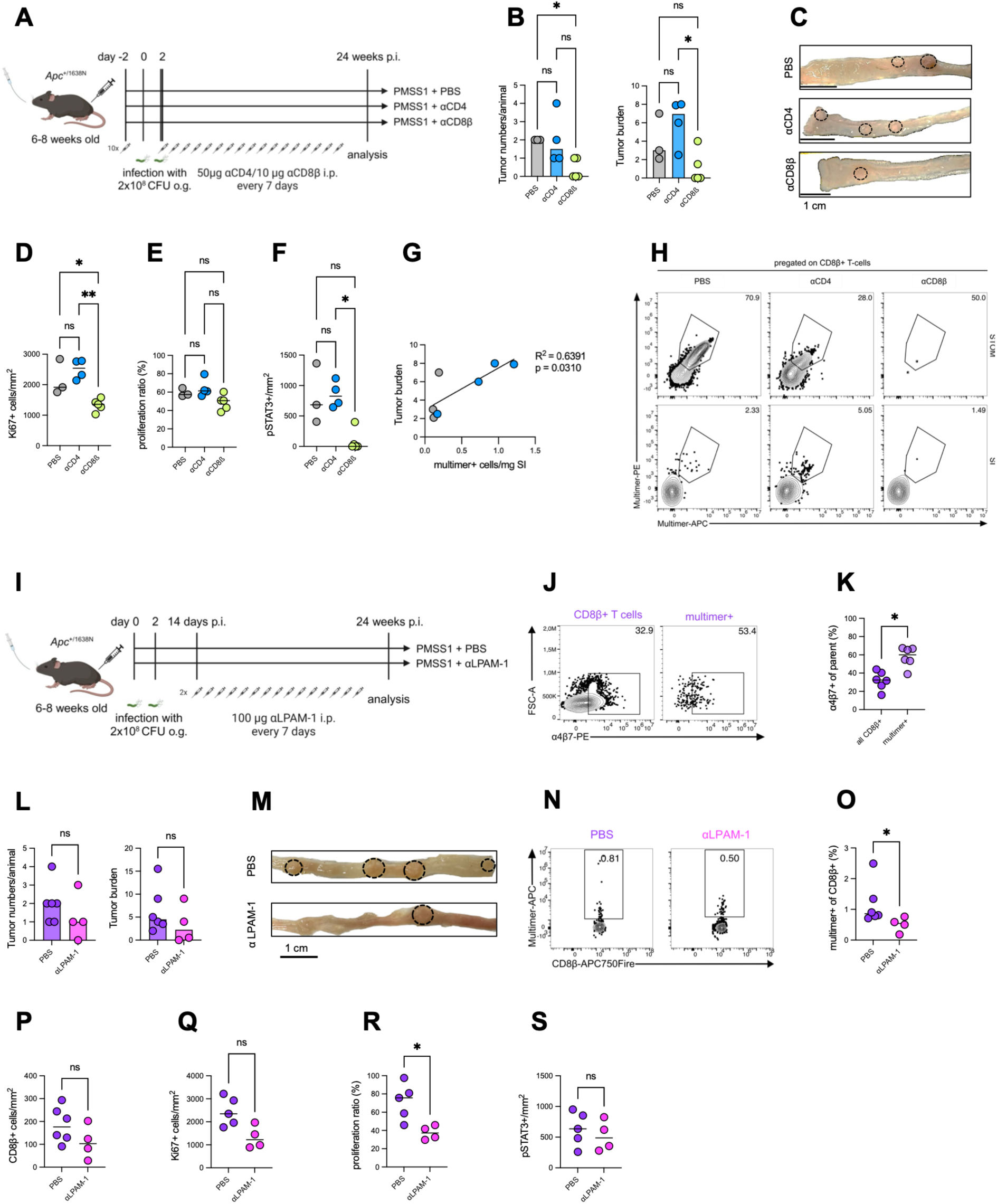
CD8^+^ T cells are indispensable for CagA+ *Hp*-induced intestinal tumorigenesis. (A) Setup. Six- to eight-week-old *Apc*^+/1638N^ mice received 2 × 10^8^ CFU PMSS1 by oral gavage on days 0 and 2. Mice received PBS, anti-CD4 (αCD4), or anti-CD8β (αCD8β) on day −2 intraperitoneally (i.p.) and every 7 days from day 2 until analysis at 24 weeks p.i. (doses in STAR Methods). (B) Tumor number and tumor burden (sum of tumor sizes per mouse, mm) in the SI. (C) Representative proximal SI; tumors circled. (D-F) Ki67+ cells per mm^2^ (D), Ki67+ proliferation index (%, ratio of proliferation zone length to total villus length; E), and pSTAT3+ cells per mm^2^ (F) in the SI epithelium. (G) Linear regression of pMHC multimer^+^ CD8β^+^ T cells per mg SI tissue versus tumor burden in PBS- and αCD4-treated mice. αCD8β-depleted mice were excluded, as near-complete depletion would dominate the regression (n = 7; R2 = 0.6391, P = 0.0310). (H) Representative flow cytometry of pMHC multimer^+^ CD8β^+^ T cells from the stomach and the combined LP and IE compartments of the SI. (I) Setup. Apc^+/1638N^ mice were infected as in (A) and received PBS or anti-LPAM-1 (αLPAM-1) on day 14, followed by i.p. injections every 7 days until analysis at 24 weeks p.i. (doses in STAR Methods). (J and K) Representative plots (J) and frequency (K) of α4β7^+^ cells among CD8β^+^ T cells and among pMHC multimer^+^ CD8β^+^ T cells in the SI. (L) Tumor number and tumor burden in the SI of PBS- and αLPAM-1-treated mice. (M) Representative proximal SI of the same groups; tumors circled. (N and O) Representative plots (N) and quantification (O) of pMHC multimer^+^ CD8β^+^ T cells in the SI. (P-S) CD8β^+^ cells per mm^2^ (P), Ki67+ cells per mm^2^ (Q), Ki67+ proliferation index (%; R), and pSTAT3+ cells per mm^2^ (S) in the SI epithelium of PBS- and αLPAM-1-treated mice. All mice were PMSS1-infected *Apc*^+/1638N^ mice analyzed at 24 weeks p.i. unless indicated otherwise. Symbols, individual mouse; bars, median. One-way ANOVA with Tukey’s test (D and E), Kruskal-Wallis with Dunn’s test (B and F), paired t test (K), or Mann-Whitney U test (L and O-S). \**p* < 0.05, \*\**p* < 0.01; ns, not significant, *p* > 0.05. n = 4–6 mice per group from four independent experiments.

Strikingly, mice depleted of CD8β^+^ T cells, but not CD4^+^ T cells, showed significantly reduced tumor incidence and tumor burden (Figures 7B and 7C). Consistently, depletion of CD8β^+^ T cells abrogated epithelial proliferation and STAT3 signaling in *Apc*-mutant mice (Figures 7D-7F and Figure S6F), identifying the CagA-induced CD8^+^ T cell infiltrate as the main cause of the phenotype. Importantly, greater dissemination of CagA-specific CD8β^+^ T cells to the SI tissue correlated with higher tumor burden in non-CD8β-depleted mice (Figures 7G and 7H), underscoring their pro-tumorigenic capacity. The fraction of CD8^+^ T cells cells expressing α4β7, which mediates T cell homing to intestinal mucosa through its ligand MAdCAM-1^45^, was twofold enriched in the CagA-specific population (Figures 7J and 7K). We therefore blocked this axis with the anti-α4β7 antibody αLPAM-1 (anti-Lymphocyte Peyer´s patch adhesion molecule-1; a murine analog to Vedolizumab proven to mitigate colitis^46,47^,). *Apc*^+/1638N^ mice were infected with PMSS1 and received weekly αLPAM-1 from day 14, after initial priming, until analysis at 24 weeks (Figure 7I). CFU levels were again unaffected by treatment (Figure S6G). αLPAM-1 reduced tumor numbers and tumor burden in the SI, albeit not significantly (*p* = 0.3313 for tumor numbers, *p* = 0.2719 for tumor burden; Figures 7L and 7M, *n* = 4-6 mice per group), and reduced the frequency of CagA-specific CD8^+^ T cells in the SI (Figures 7N and 7O). This reduction was less complete than that observed after CD8β^+^ depletion, which may explain the non-significant reduction in tumor burden and reflect an alternative homing pathway or a loss of antibody efficacy over the 24 weeks. Moreover, treated mice also showed slightly fewer CD8^+^ T cells, significantly reduced proliferation, and fewer pSTAT3+ cells in the intestinal epithelium (Figures 7P-S). Together, these findings identify the CD8^+^ T cell infiltrate as a required effector of *Hp*-induced intestinal tumorigenesis and place the dissemination of CagA-specific CD8^+^ T cells upstream of this effector, followed by the recruitment of bystander CD8^+^ T cells.

## DISCUSSION

We identify gastric *Hp* infection as a driver of intestinal tumorigenesis through a largely CagA-dependent immunological mechanism: CagA-specific CD8^+^ T cells disseminate to the gut epithelium, where they establish a pro-inflammatory, tumor-promoting environment marked by infiltration of effector cytotoxic CD8^+^ T cells alongside CagA-specific cells. CagA-independent changes in the microbiota and epithelial barrier homeostasis contribute additionally to tumor development in the *Apc*-mutant mouse model.

CagA is an established oncoprotein of *Hp*^9,48^. Translocated directly into gastric epithelial cells^5^, it activates pro-oncogenic pathways and promotes epithelial-mesenchymal transition^49^. It is processed by the MHC class I machinery for presentation to CD8^+^ T cells (Koch et al. 2026, submitted). CagA translocation consequently reshapes the gastric immune infiltrate, as previously shown in mice^10,11^. Here, we found that this response consisted of massively expanded, almost monoclonally appearing CD8^+^ clonotypes that recognize a single H2-D^b^ epitope (VGVTNGVSHL) of the PMSS1 CagA protein — and surprisingly, the same clonotypes were abundant in the intestinal and colonic mucosa. Because *Hp* colonization is restricted to the stomach^50,51^ and CagA acts only after translocation into host cells^5^, a direct interaction with the gut epithelium is unlikely. Our study instead establishes dissemination of CagA-specific CD8^+^ T cells as a major mechanism by which this virulence factor promotes carcinogenesis in the distant intestinal mucosa.

Profiling T cells across compartments and time points indicates that dissemination of CagA-specific CD8^+^ T cells precedes, and is closely associated with, the pro-inflammatory milieu of the gut epithelium, rather than occurring alongside the emerging CD8^+^ T cell population. Relative to SLOs, CagA-specific CD8^+^ T cells were enriched in the gut epithelium, suggesting active trafficking and retention rather than transient migration. Dissemination varied among clones, so a large gastric clone size did not translate into high gut abundance; nonetheless, the frequency of CagA-specific CD8^+^ T cells correlated with tumor burden. Dissemination to the intestine occurred as early as 4 weeks after the initial pathogen encounter, with CagA-specific cells reaching 1-2% of all CD8^+^ T cells and already displaying an activated effector phenotype. They preceded the non-CagA-specific effector cytotoxic CD8^+^ T cells, which appeared later and whose pro-inflammatory transcriptomic score increased over time. This larger bystander population represents the immediate downstream carcinogenic effector, as CD8^+^ T cell depletion reversed the phenotype, but induction of CagA-specific CD8^+^ T cells initiated the sequence. Analogous mislocalization of antigen-specific T cells drives pathology distant from the priming site^52^, and T cells primed at one mucosal site share TCR clonotypes across tissues and acquire pathogenic features in the inflamed human intestine^53^, mirroring the cross-tissue clonal relationship we describe.

After initial colonization, naïve CagA-specific CD8^+^ T cells are likely primed in the gut-associated secondary lymphatic organs, namely GLNs, MLNs, and PPs. Although their detection at different time points cannot establish the priming site, gastric CD4^+^ T cell responses to *Hp* require small intestinal PPs^54,55^, suggesting that activated CagA-specific CD8^+^ T cells may similarly enter the circulation and subsequently home to the gastric mucosa. However, as these studies addressed CD4^+^ T cell responses, this remains inferential. Circulating pMHC multimer^+^ CD8^+^ T cells already express the α4β7 integrin, consistent with gut imprinting during priming. Notably, these cells acquire an effector profile even in intestinal compartment lacking their cognate antigen. α4β7 engages MAdCAM-1 on intestinal venules^56^, and its antagonist vedolizumab reduces gut lymphocyte trafficking in IBD^57^. Accordingly, its murine analog, LPAM-1, partially reduced CagA-specific and total CD8^+^ T cell infiltration and epithelial changes in *Apc*^+/1638N^ mice, although tumor reduction did not reach statistical significance. Unlike gastric and circulating CagA-specific CD8^+^ T cell responses, which contract following *Hp* eradication, intestinal populations of the same clones remain unaffected. Together with the comparably low, infection-independent TCR signaling in this compartment, this confirms that CagA recognition is not required to establish and maintain CagA-specific CD8^+^ T cells in the gut. Their migration to intestinal tissues in GF mice further argues against microbiome-derived cross-reactivity. Nevertheless, host-reactive T cells can drive intestinal inflammation, as established in graft-versus-host disease^58,59^. Thus, we cannot exclude cross-reactivity with intestinal (auto)antigens, as described for commensal-derived epitopes recognized by T cells specific for host antigens ^60,61^.

Although intestinal CD8^+^ T cells are classically regarded as anti-tumor effectors^62^, microbiota-driven increases in colonic CD8^+^ IFNγ^+^ cells can instead promote tissue damage and tumorigenesis^63^. The pathogenic potential of chronically activated intestinal CD8^+^ T cells is exemplified by celiac disease, where IL-15/NKG2D-licensed cytotoxic IELs drive epithelial destruction^64^, and NKR-expressing CD8^+^ T cells mediate intestinal damage in parallel with gluten-specific CD4^+^ T cells^65^, and are clonally expanded to a greater extent than gluten-specific CD4^+^ T cells^66^. We propose that CagA-specific CD8^+^ T cells acquire an effector cytotoxic TRM phenotype and enter the gut via α4β7, initiating a similar inflammatory cascade that recruits and activates bystanders, whose infiltration correlated with tumor burden in *Apc*-mutant mice. The CagA-independent Treg/Th17 imbalance and microbiota alterations may further sustain bystander recruitment, resulting in higher cytotoxicity, terminal effector, and TRM signatures than in PMSS1Δ*cagA*-infected mice. T cell-derived IFNγ can program intestinal stem cell death through JAK/STAT signaling in the epithelium^58^, linking this phenotype to epithelial injury and STAT3-driven proliferation that promote colitis-associated carcinogenesis^41,42^. Also, during viral infection, antigen-specific CD8^+^ T cells can initiate tissue inflammation that licenses antigen-independent bystander CD8^+^ T cells to acquire TCR-independent cytotoxic functions, which in turn mediate tissue damage^67^. Importantly, we found the same CagA-dependent CD8^+^ T cell recruitment and increased epithelial proliferation and STAT3 signaling in human colon biopsies.

Eradication of *Hp* is an established strategy to prevent gastric cancer^68–70^, and epidemiological data suggest it may also reduce CRC risk^25,71,72^, most pronouncedly in patients at high genetic risk and those seropositive for CagA^38^. However, whether eradication can reverse an already established, immune-driven phenotype was unknown. We therefore asked, in a long-term infection model, whether the CagA+ *Hp*-induced intestinal alterations remain reversible, as after short-term infection^34^, or whether prolonged infection passes a point of no return. Even without continuous antigen exposure, CagA-specific CD8^+^ T cells persisted in intestinal and gastric mucosa and expressed CD69 and CD103, features of true tissue residency^73,74^. Their persistence was nonetheless dissociated from ongoing inflammation, as the overall pro-inflammatory phenotype and the CD8^+^ T cell population declined after eradication, although we did not detect long-term transcriptional differences in the remaining CD8^+^ T cells between infected and eradicated mice. Thus, under the conditions examined, persistence did not equate to elevated sustained intestinal inflammation. This dissociation has translational implications: eradication attenuated the inflammatory phenotype and may therefore provide benefit beyond gastric cancer prevention and beyond early infection. Consistently, previously CagA+ *Hp*-infected and eradicated patients showed a modest decrease in colon epithelial changes. Conversely, the durable tissue-resident CagA-specific population suggests that the immunological imprint of infection outlasts the bacterium, which, together with the pronounced risk reduction in CagA-positive and genetically predisposed individuals^38^, supports CagA serostatus as a candidate criterion for prioritizing eradication and colorectal cancer surveillance.

Our study provides a mechanistic framework for how gastric CagA+ *Hp* infection increases CRC risk, in which dissemination of antigen-specific CD8^+^ T cell clones to sites other than those of the inducing infection disrupts tissue homeostasis. Understanding such potentially general concepts of systemic immunity may enable additional therapeutic strategies in infection-induced diseases.

### Limitations of the study

Several limitations apply. First, the high spontaneous tumor burden of the *Apc*^+/1638N^ model and increased mortality under chronic infection limited infection to 24 weeks, restricting group sizes and statistical power. We could therefore not directly assess how chronic *Hp* infection and eradication affect intestinal tumorigenesis, although reduced intestinal inflammation after late eradication in WT mice suggests that clearance may also affect tumor burden. Tumor endpoints reflect intestinal rather than specifically colonic neoplasia, while colonic analyses in mice and humans were confined to epithelial and immune phenotypes. Second, infection and eradication timing could not be controlled in patients for ethical reasons and paired gastric and colonic samples with known *Hp* and CagA status were scarce. We could therefore not demonstrate CagA-specific CD8^+^ T cell responses or stomach-colon TCR overlap in humans, although murine findings converge with epidemiological evidence linking *Hp* infection to CRC. Third, CD8β depletion and α4β7 blockade target the entire CD8^+^ T cell compartment, so the contributions of CagA-specific and bystander cells cannot be disentangled. Fourth, due to experimental setup, scRNA/TCR-seq samples from different timepoints were processed in separate batches, potentially introducing batch effects, although data were normalized to internal controls where applicable. Finally, pMHC multimer-based assignment of CagA specificity is subject to error in both directions, and pMHC multimer^-^ cells that are nonetheless CagA-reactive may have been missed. Such misclassifications would dilute group differences and render the reported effects conservative.

## RESOURCE AVAILABILITY

### Lead contact

Further information and requests for resources and reagents should be directed to and will be managed by the lead contact, Prof. Dr. Markus Gerhard.

### Materials availability

This study did not generate new unique reagents.

### Data and code availability

Single-cell RNA and TCR sequencing data will be deposited at GEO and will be publicly available as of the date of publication. The 16S rRNA gene amplicon sequencing data have been deposited at the European Nucleotide Archive. All original code will be available at GitHub and archived at Zenodo upon publication. Any additional information required to reanalyze the data reported in this paper is available from the lead contact upon request.

## Acknowledgements

We thank all members of the Gerhard/Mejías-Luque and Busch laboratories for experimental assistance and critical discussions; K. Moukarzel for Jurkat reporter cell lines expressing the murine CD8αβ co-receptor; A. Dietl and S. Wagner for experimental support, S. Schwamberger and the ZIEL Gnotobiotic Facility, as well as M. Basic and S. Bolsega (Hannover Medical School), for support with gnotobiotic animal experiments; and K. Seidel, R. Lang, and M. Kirstein for advice on animal experimental design and welfare. This work was supported by the Deutsche Forschungsgemeinschaft (DFG, German Research Foundation), project numbers 395357507 (SFB 1371, Microbiome Signatures), 535013688, 452881907 (SFB-TRR 338/3), and 556014269.

## Authorship Contributions

Conceptualization: V.E., M.R.A.K, R.M.L; M.G. – Formal analysis: V.E., M.R.A.K, L.H. – Investigation: V.E., M.R.A.K – Methodology: V.E., M.R.A.K – Experimental support: N.H., L.S., A.R., R.G., A.M., A.B., M.S., M.H. – Funding acquisition: R.M.L; M.G. – Resources: A.H., D.H.B., M.L., M.V., B.S. – Writing – original draft: V.E., M.R.A.K – Writing – review & editing V.E., M.R.A.K, R.M.L; M.G., D.H.B.

## Declaration of generative AI and AI-assisted technologies in the writing process

During the preparation of this work the authors used Claude (Anthropic) to improve the readability and language of the manuscript and Grammarly for grammar and spelling checks. After using these tools, the authors reviewed and edited the content as needed and take full responsibility for the content of the publication.

## STAR★METHODS

### KEY RESOURCES TABLE

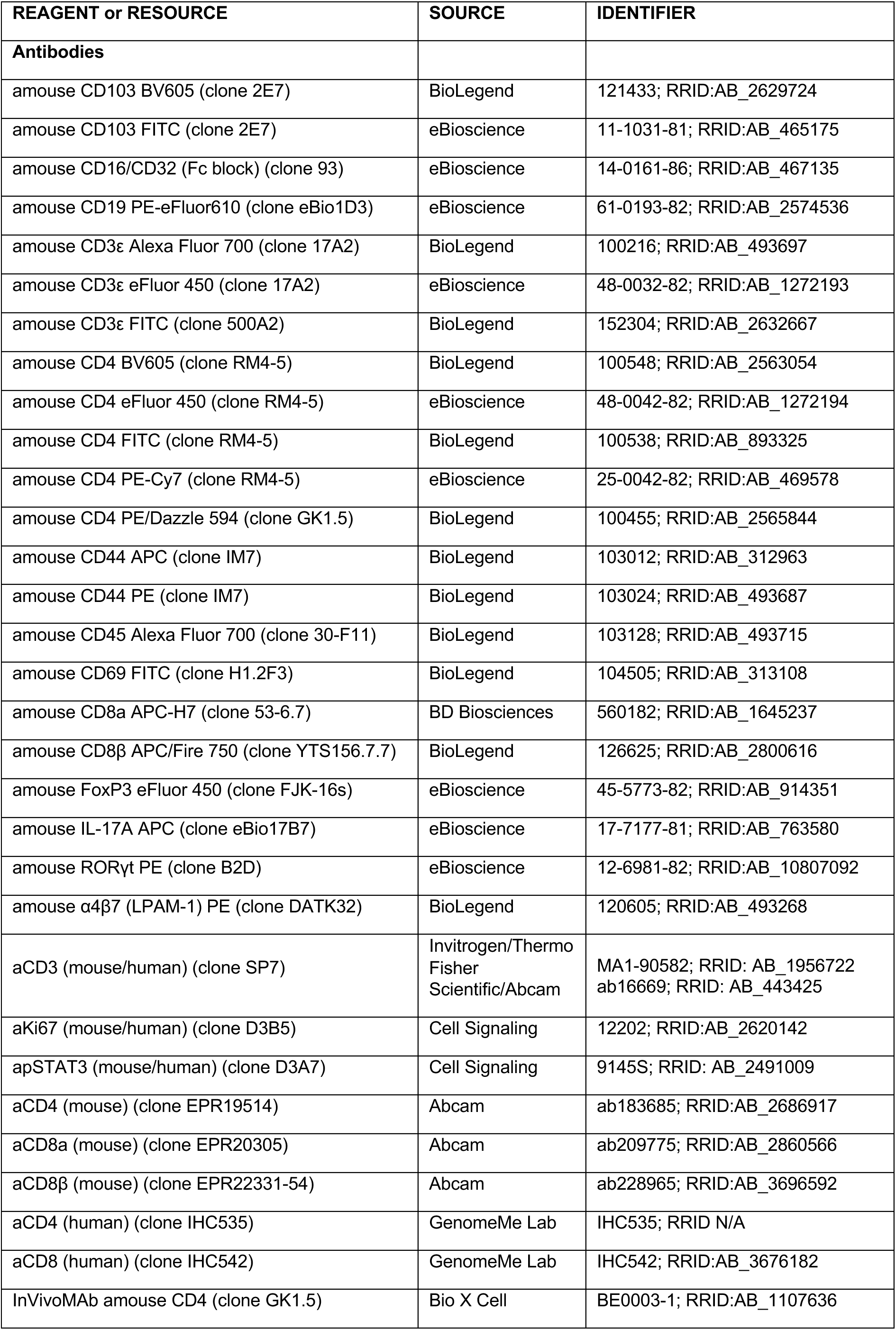
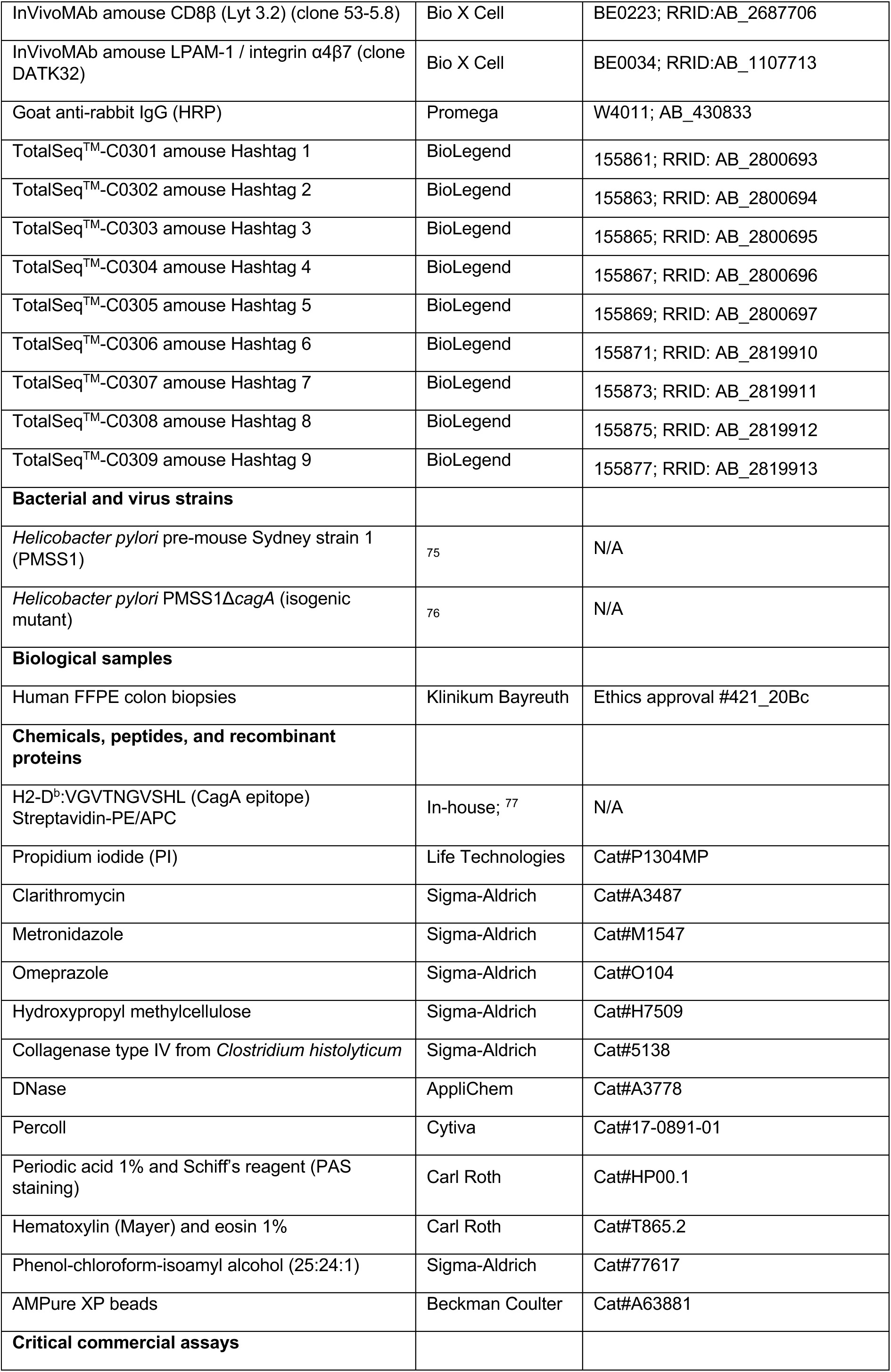
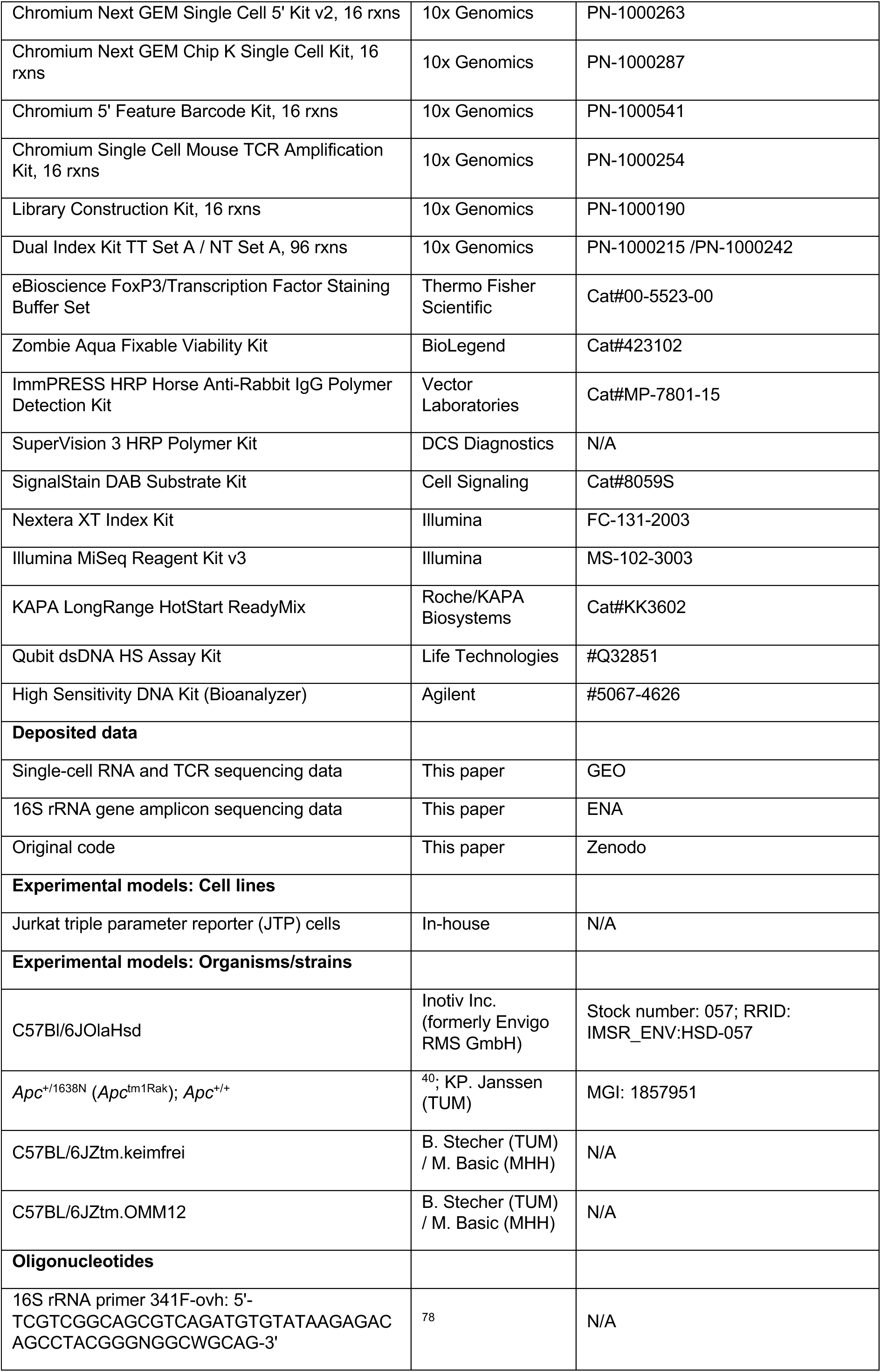
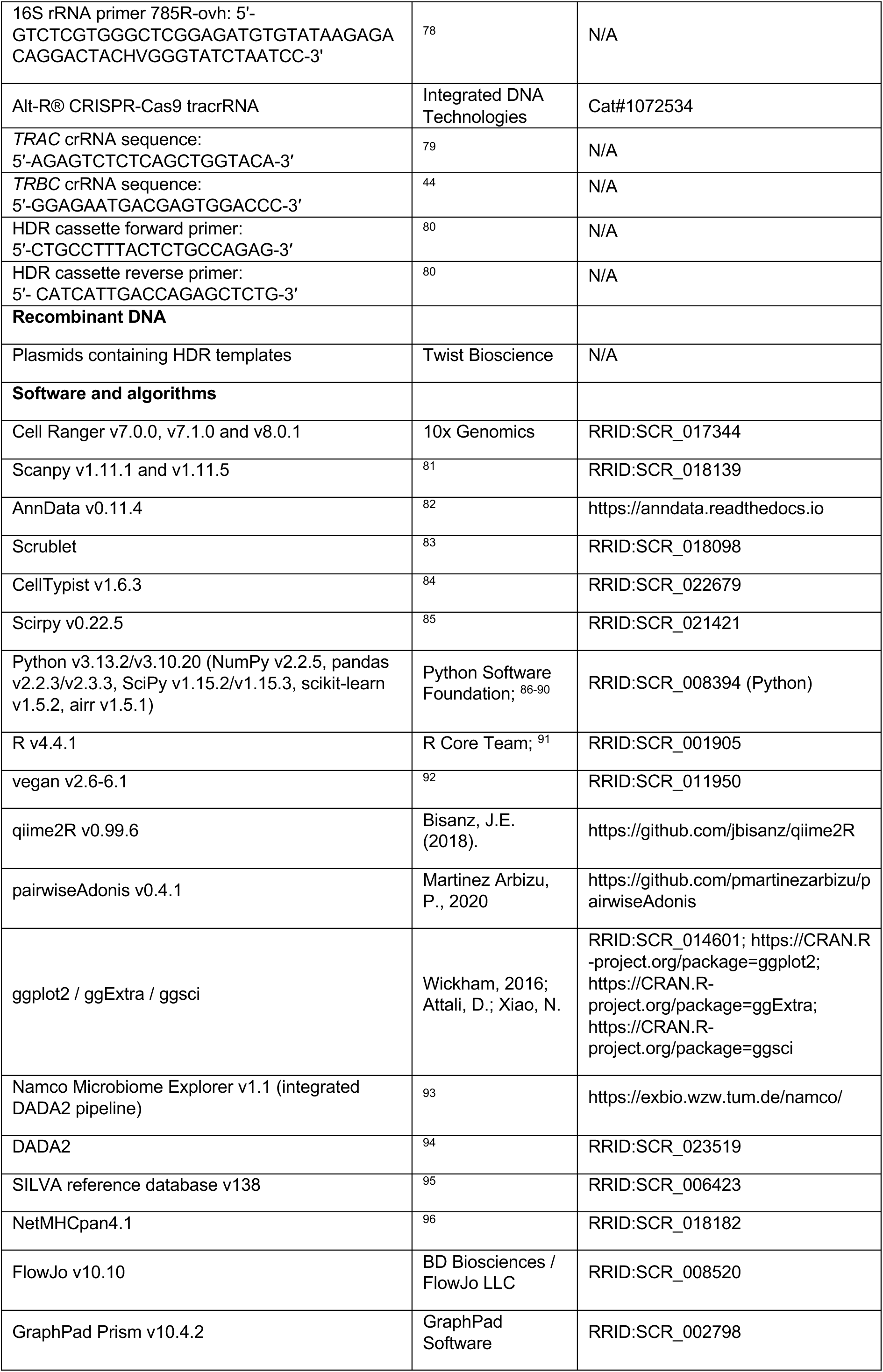
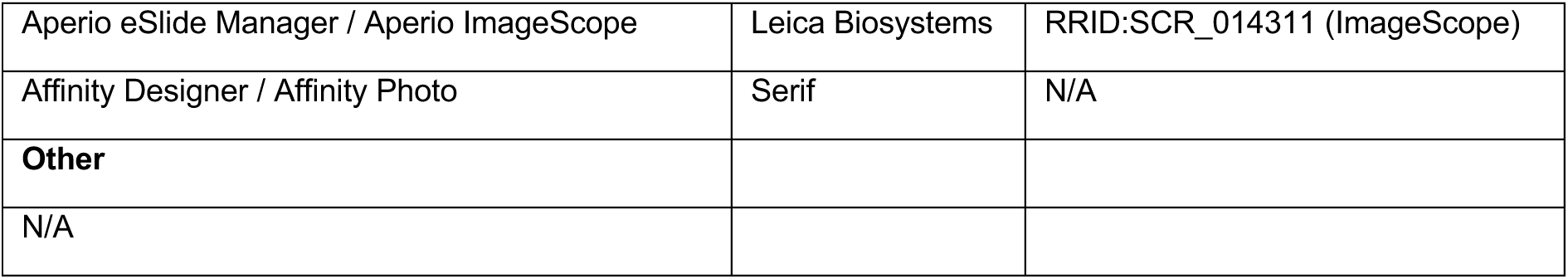

### EXPERIMENTAL MODEL AND STUDY PARTICIPANT DETAILS

#### Mice

Female C57BL/6 mice were purchased from Inotiv (formerly Envigo). *Apc*^+/1638N^ mice (initially provided by K.-P. Janssen, Klinikum rechts der Isar, TUM) were bred in-house and genotyped from ear-punch DNA; both female and male *Apc*^+/1638N^ mice were co-housed with WT (*Apc*^+/+^) littermate controls and included in experiments. Mice were housed at the Institute for Medical Microbiology, Immunology and Hygiene, TUM, under specific pathogen-free (SPF) conditions on a standard diet with water ad libitum and a 12-h light/dark cycle. Female and male germ-free (GF) and Oligo-Mouse-Microbiota 12 (OMM^12^)-colonized C57BL/6 mice were provided by Dr. Marijana Basic (Medizinische Hochschule Hannover) and housed at the ZIEL Institute for Food and Health, TUM, Freising under germ-free conditions on a standard diet with water ad libitum and a 12-h light/dark cycle. All experiments were performed in accordance with European guidelines and approved by the Government of Upper Bavaria (Az. ROB-55.2-2532.Vet_02-17-161, -18-18, -19-95, -19-191, and -22-162). Mice were assigned to experimental groups at random within litters and cages.

#### Human samples

Eighty-four human FFPE colon biopsies were obtained from Klinikum Bayreuth (ethics approval #421_20Bc). All donors gave written informed consent. Donor *Hp* infection and eradication status were determined from serum (recomWell Helicobacter IgG; Mikrogen), and strain-specific virulence factors from recomLine Helicobacter IgG (Mikrogen); infection was confirmed histologically in matched gastric biopsies (M. Vieth, University of Bayreuth). Sex, age group, and *Hp* status are given in the Supplement. Table 2.

#### Jurkat triple-parameter reporter cell lines

Jurkat triple-parameter reporter (JTP) cells, a Jurkat E6.1-derived line carrying three stably integrated transcription-factor reporter cassettes: NF-kB::eCFP, NFAT::eGFP, and AP-1::mCherry ^97,98^, were used. All TCR reconstitution was performed in JTP whose *CD4* gene was replaced by the murine CD8αβ co-receptor and that already underwent a CRISPR-Cas9 mediated knock-out of the TRBC1/2 gene using crRNA *TRBC* and the method described below. Cells were maintained in RPMI-1640 without L-glutamine supplemented with 10% (v/v) heat-inactivated FCS, 5 mM HEPES, 4 mM L-glutamine, 0.05 mM 2-mercaptoethanol, 77 U mL-1 penicillin, 0.08 mg mL-1 streptomycin and 0.02 mg mL-1 gentamicin (complete medium, RPMI SC+). An otherwise identical, antibiotic-free formulation (RPMI SC-) was used during and immediately after nucleofection. Cultures were kept at 37 °C and 5% CO2 in a humidified incubator, split every two to three days and maintained between 0.05 x 10^6^ and 1 x 10^6^ cells mL^-1^; concentration of viable cells were determined by trypan blue exclusion on a Neubauer chamber.

### METHOD DETAILS

#### *Hp* infection

*Hp* pre-mouse Sydney strain 1 (PMSS1) and its isogenic PMSS1Δ*cagA* mutant were grown on Wilkins-Chalgren (WC) Dent agar (vancomycin, trimethoprim, cefsulodin, amphotericin) under microaerophilic conditions (5% O₂, 10% CO₂). Mice were infected at 6-8 weeks of age by oral gavage twice within 72 h with 2 × 10^8^ CFU of PMSS1 or PMSS1Δ*cagA* in 200 µL brain-heart-infusion (BHI) medium supplemented with 20% FCS for distinct timepoints as indicated in the experiments. *Hp* colonization was quantified after sacrifice by plating serial dilutions of stomach homogenate in BHI + 20% FCS on WC Dent agar plates containing bacitracin (200 mg/L), nalidixic acid (10 mg/L), and polymyxin B (3 mg/L), with chloramphenicol (10 µg/mL) added for PMSS1Δ*cagA*, and counting colony-forming units (CFU) per mg tissue after 5 days.

#### *Hp* eradication

Mice infected for 4 or 24 weeks with PMSS1 were treated with the “Italian triple therapy”, which consists of the antibiotics clarithromycin (7.1 mg/kg/day) and metronidazole (14.2 mg/kg/day), dissolved in 200 µL PBS, plus the proton-pump inhibitor omeprazole (400 µmol/kg/day) in 200 µL 2.5% hydroxypropyl-methylcellulose (pH 9). Mice were orally gavaged twice daily for 7 consecutive days, with antibiotics administered 30 min after omeprazole ^10^. Mice were analyzed 8, 16, or 20 weeks after therapy.

#### T cell depletion and integrin blockade

T-cell depletion during infection was achieved using monoclonal antibodies against CD4 (InVivoMAb anti-mouse CD4, clone GK1.5, catalog #BE0003-1, Bio X Cell) and CD8β (InVivoMAb anti-mouse CD8β (Lyt3.2), clone 53-5.8, catalog #BE0223, Bio X Cell) as described previously ^10^. CD8β was selected as the target antigen instead of CD8α because it is more specific for cytotoxic CD8⁺ T-cells, whereas CD8α can also be expressed on dendritic cells (DCs), macrophages, NK cells, TCRγδ⁺ cells, and other T-cell subsets. The required amount of antibody was diluted in 100 µL of PBS and administered intraperitoneally (i.p.) to the mice, while control animals received 100 µL of PBS alone. For initial depletion, 100 µg of antibody was injected two days prior to infection (day -2). To maintain depletion over 24 weeks, antibodies were re-administered every seven days, using 50 µg of anti-CD4 and 10 µg of anti-CD8β per dose. Effective depletion was verified by flow cytometric analysis of blood samples at 8 and 12 weeks, as well as by flow cytometric analysis of blood, spleen, SI, and gastric tissue at the endpoint of the experiment (24 weeks).

The αLPAM-1 treatment was initiated 14 days after the initial PMSS1 infection with a single dose of 200 µg of InVivoMab anti-mouse LPAM-1 (Integrin α4ß7) (Clone DATK32, catalog #BE0034, Bio X Cell) antibody diluted in 100 µL PBS by i.p. administration and was continued every 7 days by i.p. injection of 100 µg of the antibody diluted in 100 µL PBS. Control mice received 100 µL PBS alone. The effectiveness of the treatment was verified by flow cytometric analysis of blood, spleen, SI, and gastric tissue at the endpoint of the experiment (24 weeks).

### Flow cytometry

#### Lymphocyte isolation

##### Gastric lymphocyte isolation

A Bullet Blender–based method established in our lab ^10,11^ was used to prepare single-cell suspensions from mouse gastric mucosa. Stomachs were cut into longitudinal and transverse fragments (10–20 mg) and incubated in 20 mL HBSS-EDTA at 37 °C for 30 min with gentle agitation (200 rpm). The suspension was then passed through a 100 µm cell strainer. The flow-through, containing intraepithelial cells (IEL), was washed in HBSS containing Ca²⁺/Mg²⁺, centrifuged (400 g, 10 min), and resuspended in 200 µL of RPMI medium. For isolation of lamina propria lymphocytes (LPL), the remaining tissue fragments were transferred to 2 mL tubes containing two steel beads and 1 mL of digestion solution (RPMI medium supplemented with collagenase and DNase). After incubation at 37 °C for 45 min (200 rpm), samples were mechanically disrupted in a Bullet Blender for 30 sec and then incubated for an additional 15 min. The digested material was filtered through a 70 µm strainer into a chilled Petri dish, rinsed, and transferred to a 15 mL tube. The cell suspension was washed twice with RPMI medium, centrifuged (400 g, 7 min), and the final cell pellet was resuspended in RPMI medium for further processing.

##### Small intestinal and colonic lymphocyte isolation

Harvested intestinal (250-500 mg) and colonic (50-150 mg) tissue was cut open longitudinally and divided into two to three pieces (1-2cm) after removing Peyer’s Patches from the SI and adjacent tissue. Subsequently, tissue pieces were treated with 30mM EDTA for 30 min at 4° C and kept shaking. The supernatant containing IEL was filtered first through a 100 µm strainer, subsequently through a 40 µm strainer and then centrifuged (600g, 20 min, 4° C) and washed once in FACS buffer. Tissue pieces were further digested with 0.5mg/mL collagenase from Clostridium histolyticum Type IV (Sigma Aldrich) and 10 μg/mL DNase I (Applichem) at 37° C for 12, 20 and 30 min and mechanically dissociated by pipetting until the tissue dissociated. Filtered and centrifuged LP cell suspensions were density-separated using 40% and 80% Percoll gradients (Thermo Fisher). Separated LPLs were washed once in FACS buffer. IEL and LPL were processed and analyzed together, except for analyses of the transcription factors RORγ and FoxP3 in CD4⁺ T cells.

##### Lymphocyte isolation from secondary lymphatic organs (SLOs)

Lymphocytes from gastric lymph nodes (GLN), mesenteric lymph nodes (MLN), and Peyer’s patches (PP) were obtained by mechanical disruption through a 70 µm cell strainer using a rubber plunger. The strainer was rinsed with RPMI medium supplemented with 10% FCS, and the resulting cell suspension was centrifuged (400 × g, 7 min). Cells were washed once with RPMI medium containing 10% FCS, centrifuged again (400 × g, 7 min), and subsequently resuspended in an appropriate volume of RPMI medium supplemented with 10% FCS for further processing.

##### Splenocyte isolation

The harvested spleen was collected in 5 mL PBS on ice and then directly pressed through a 70 µm strainer using a rubber plunger, followed immediately by erythrocyte lysis with 5 mL red blood cell lysis buffer at room temperature (RT). Lysis was stopped by adding 10 mL PBS, followed by centrifugation (400 g, 7 min). After removing the supernatant, the pellet was resuspended in RPMI medium supplemented with 10% FCS, centrifuged again, and then diluted to an appropriate volume of RPMI medium for further processing.

##### Lymphocyte isolation from blood

Blood was drawn from mice immediately after euthanasia by puncturing the heart with a 1 mL syringe. Blood was lysed for 5 to 10 min in 5 mL red blood cell lysis buffer at RT. Lysis was stopped by adding 10 mL PBS, cells were centrifuged (400 g, 7 min), and washed once with FACS buffer. The pellet was resuspended in an appropriate volume of RPMI medium containing 10% FCS for further processing.

#### Antibody and peptide-MHC (pMHC) multimer staining

Cells in V-bottom plates were Fc-blocked (anti-CD16/CD32, 1:500) and stained for viability (Zombie Aqua 1:1000, or propidium iodide [PI] 1:1000) in PBS (30 min, 4 °C), then stained with surface antibodies (Key Resources Table) in FACS buffer. For transcription-factor staining, cells were fixed and permeabilized (Foxp3 Transcription Factor Staining Buffer Set, eBioscience) and stained 30 min at 4 °C. SI or splenic cells served as fluorescence-minus-one (FMO) controls. Samples were acquired on a CytoFlex S or LX (Beckman Coulter) and analyzed in FlowJo v10.10.0.

For pMHC staining, biotinylated H2-D^b^:VGVTNGVSHL monomers to detect CagA-specific CD8^+^ T cells were refolded as described ^77^ and provided by the Busch laboratory. pMHC multimers (tetramers) were assembled by combining 0.4 µg monomer with 0.5 µg streptavidin-PE, -APC, or -BV421 per 5 × 10^6^ cells (≥30 min on ice, in the dark). Cells were stained 30 min on ice; surface antibodies were added for the final 20 min, followed by PI staining. For scRNA-seq, VGVTNGVSHL was loaded onto biotinylated H2-D^b^ easYmers (ImmunAware) and pMHC multimerized with streptavidin-APC per the manufacturer’s instructions.

#### Gating strategy

Lymphocytes were gated on size and granularity (FSC/SSC), singlets (FSC-A versus (vs.) FSC-H), and live cells (Zombie Aqua−); CD45^+^ CD3^+^ cells were then split into CD4^+^ and CD8^+^ subsets for transcription-factor or pMHC multimer/TRM/αLPAM-1 analysis (gating in Figure S1K and S4E).

### Histology and immunohistochemistry

#### Tissue preparation

After euthanasia, the glandular stomach was separated from the forestomach, opened along the greater curvature, cleaned, rinsed with ice-cold PBS and prepared as longitudinal strips. The SI (pylorus to caecum) and colon (caecum to anus) were excised, flushed with ice-cold PBS, and intestinal contents were collected. Swiss rolls from both tissues were prepared and fixed in 4% formaldehyde for at least 48 h, dehydrated, paraffin-embedded, and sectioned at 4 µm with a microtome (Leica). Remaining stomach, as well as intestinal and colonic tissue, was opened longitudinally, rinsed with ice-cold PBS, and collected for lymphocyte isolation as described.

#### Immunohistochemical staining

Immunohistochemical (IHC) staining of murine tissue samples was performed either manually or automatically using the DCS delta.36 automated staining system (DCS Innovative Diagnostik-Systeme). For automated staining, the ImmPRESS HRP Horse Anti-Rabbit IgG Polymer Detection Kit, Peroxidase (VectorLabs) was used according to the manufacturer’s HRP Super protocol. FFPE tissue sections (4 µm thick) were incubated at 60 °C for 30 min and subjected to automated dewaxing and antigen retrieval using the system’s built-in TR1 Retrieval Buffer (pH 9) or TR2 Retrieval Buffer (pH 6) at 100 °C for 30 min. Primary monoclonal antibodies were incubated for 1 h at RT. After washing, sections were incubated with an HRP-conjugated secondary antibody for 30 min at RT and developed using DAB chromogen. Sections were counterstained with hematoxylin for 3 min, washed in tap water, dehydrated through 50%, 70%, 90%, and 100% ethanol for 5 min each, cleared in xylene (3 × 10 min), and mounted.

For manual IHC staining, FFPE sections were incubated at 60 °C for 30 min, deparaffinized in xylene (3 × 10 min), and rehydrated through a descending ethanol series consisting of 100% ethanol (2 × 10 min), followed by 90%, 70%, and 50% ethanol for 5 min each, and a final rinse in distilled water. Antigen retrieval was performed using 10 mM sodium citrate buffer (pH 6) for surface antigens or 1 mM EDTA buffer (pH 8) for intranuclear epitopes for 10 min in a pressure cooker. Slides were incubated with 10% H₂O₂ for 10 min to block endogenous peroxidase activity, washed with TBS-T, and blocked with 5% goat serum for 1 h at RT. Primary antibodies diluted in Antibody Diluent (Cell Signaling) were applied overnight at 4 °C. The following day, sections were incubated with HRP-conjugated secondary antibodies (Promega) for 1 h at RT. After three washes with TBS-T, antibody binding was visualized using DAB (Cell Signaling). Sections were counterstained with hematoxylin for 3 min, rinsed with tap water, dehydrated through 50%, 70%, 90%, and 100% ethanol for 5 min each, cleared in xylene (3 × 10 min), and mounted.

IHC staining of human FFPE biopsies was performed automatically using the DCS delta.36 automated staining system (DCS Innovative Diagnostik-Systeme). The SUPER Vision 3 DAB Detection Kit was used according to the manufacturer’s standard HRP Plus protocol. FFPE tissue sections (4 µm thick) were incubated at 60 °C for 30 min and subjected to automated dewaxing and antigen retrieval using the system’s built-in TR1 Retrieval Buffer (pH 9) or TR2 Retrieval Buffer (pH 6) at 100 °C for 30 min. Primary monoclonal antibodies were incubated for 30 min, followed by incubation with an HRP-conjugated secondary antibody and visualization using DAB chromogen. Sections were counterstained with hematoxylin for 3 min, washed in tap water, dehydrated through 50%, 70%, 90%, and 100% ethanol for 5 min each, cleared in xylene (3 × 10 min), and mounted for microscopic evaluation.

#### Periodic acid-Schiff

Periodic acid-Schiff (PAS) staining was performed to detect mucopolysaccharides (mucins) and to assess mucus-producing goblet cells in small intestinal and colonic tissue. Slides were deparaffinized and rehydrated, incubated in 0.5% periodic acid for 5 min, rinsed in distilled water, and stained with Schiff’s reagent (Carl Roth) for 15 min. Following a 5 min wash in lukewarm tap water, sections were counterstained with hematoxylin for 1 min and washed again in tap water for 5 min. Finally, slides were dehydrated, mounted, and analyzed microscopically.

#### gDNA isolation and 16S rRNA sequencing

Genomic DNA (gDNA) was extracted from intestinal contents and SI tissue. gDNA isolation was performed by phenol-chloroform extraction and ethanol precipitation according to modified protocols described by ^99,100^. Briefly, samples were lysed using a Precellys® 24 homogenizer (Avantor) in DNA extraction buffer supplemented with 20% SDS and phenol-chloroform-isoamyl alcohol (PCI). Lysates were subjected to three consecutive purification steps with DNA extraction buffer and PCI before DNA was precipitated with ice-cold 100% molecular-grade ethanol (Sigma-Aldrich) and 3 M sodium acetate.

The V3-V4 region of the *16S rRNA* gene was amplified using the primer pair 341F-ovh and 785R-ovh, followed by double indexing with barcoding primers as described by ^101^. PCR amplification was performed using the KAPA LongRange HotStart ReadyMix (Roche) with an initial denaturation step at 95 °C for 3 min, followed by 25 cycles of denaturation at 95 °C for 30 s, annealing at 55 °C for 30 s, and extension at 72 °C for 30 s. A final extension step was carried out at 72 °C for 5 min, after which samples were held at 12 °C until further processing.

PCR amplicons were purified using AMPure XP magnetic beads (Beckman Coulter, USA) according to the manufacturer’s instructions. Indexing was performed using the Nextera XT Index Kit (Illumina). The final pooled library was sequenced on an Illumina MiSeq platform using the MiSeq Reagent Kit v3 (Illumina) for 600 cycles of paired-end sequencing.

### Single-cell RNA and TCR sequencing

#### Sample preparation and sorting

Single-cell suspensions from stomach, SI, colon, secondary lymphatic organs (SLOs), spleen, and blood were transferred to 96-well V-bottom plates, kept on ice, and centrifuged at 1,500 rpm for 3 min at 4 °C. After removal of the supernatant by decanting, cells were washed with FACS buffer and incubated with anti-CD16/CD32 Fc-blocking antibody (1:500) to minimize nonspecific antibody binding. Before cell sorting, a 96-well V-bottom collection plate was coated with 250 µL FCS per well for at least 4 h at 37 °C. Immediately before sorting, the FCS was removed and replaced with 100 µL FACS buffer per well. For pMHC multimer staining, cells were first labeled with the H2-Dᵇ:VGVTNGVSHL multimer conjugated to streptavidin-APC, followed by surface-antigen staining. Cells from individual donors were labeled with unique TotalSeq™-C anti-mouse hashtag antibodies targeting MHC class I and CD45. For each 1 × 10⁶ cells, 0.15 µg hashtag antibody was diluted in 10 µL FACS buffer. Before use, the DNA-barcoded antibodies were centrifuged at 14,000 × g for 10 min at 4 °C. Cells were incubated with the hashtag antibodies for 30 min at 4 °C. After the first 5 min, fluorescently labeled antibodies against CD19, CD3, CD4, CD8, and CD44 were added, and staining was continued for another 25 min at 4 °C. Immediately before sorting, propidium iodide (PI; 1:1,000) was added to distinguish viable from dead cells.

Viable CD19⁻CD3⁺ T cells were sorted into the following populations: CD4⁺CD8⁻CD44^hi^, CD4⁺CD8⁺CD44^hi^, and CD4⁻CD8⁺CD44^hi^ cells. When H2-Dᵇ:VGVTNGVSHL multimer staining was included, the respective populations were additionally separated into multimer-positive and multimer-negative subsets.

#### Library preparation and sequencing

Following cell sorting, samples were centrifuged and the supernatant was carefully removed. Cell pellets were resuspended in reverse transcription master mix supplemented with 37.8 µL nuclease-free water, and 70 µL of the resulting suspension were loaded onto a Chromium Next GEM chip (10x Genomics). Successful cell recovery and transfer were verified microscopically after each processing step. Subsequent library preparation was performed according to the manufacturer’s instructions for the Chromium Next GEM Single Cell 5′ Reagent Kits v2 (Dual Index) with Feature Barcode (10x Genomics, Rev. F). Briefly, individual cells were encapsulated into Gel Beads-in-Emulsion (GEMs), followed by cell lysis and reverse transcription, during which cell-specific barcodes and unique molecular identifiers (UMIs) were incorporated into the synthesized cDNA. Following GEM breakup and cDNA amplification, SPRI bead-based size selection was used to separate antibody-derived barcode fragments (∼180 bp) from longer mRNA-derived cDNA fragments (>200 bp). For T-cell receptor (TCR) profiling, enriched V(D)J libraries were generated by nested PCR using primers targeting TCR constant regions. Gene expression and V(D)J libraries were subsequently prepared by fragmentation, adapter ligation, and index PCR, while surface protein libraries were generated by a separate index PCR. Library quality was assessed using a High Sensitivity DNA Kit on a Bioanalyzer 2100 (Agilent), and concentrations were determined using the Qubit dsDNA High Sensitivity Assay Kit (Life Technologies). All procedures were performed using RPT filter tips and DNA LoBind tubes to minimize sample loss and contamination. Libraries were pooled according to the recommended sequencing depth of 20,000 reads per cell for gene expression libraries and 5,000 reads per cell for surface protein and V(D)J libraries. Paired-end sequencing was performed on a NovaSeq 6000 or NovaSeq X Plus platform (Illumina) using 150-cycle chemistry.

### Reexpression of TCRs and epitope mapping

#### Peptide preparation for Epitope Mapping

The amino acid sequence of the PMSS1-derived CagA (Uniprot A0A1L5BWM7) was translated into a peptide library of 292 individual 15-mer peptides that overlapped by 11 residues (off-set 4). Peptides were synthesized by Peptide Specialty Laboratories GmbH at a purity of ≥70%. Lyophilized peptides were reconstituted at 10 mg mL^-1^ in DMSO (Sigma, Cat#D8418). We created 20 overlapping peptide pools with each peptide at 0.2 mg mL^-1^ in DMSO according to a 3-D-matrix design ^102^. Each peptide was assigned to exactly three pools, with a single pool containing up to 49 peptides, and the combination of three pool identifiers was unique for every peptide, so that 7 x 7 x 6 = 294 addressable positions accommodated the 292 peptides. Pools were aliquoted and stored at -20°C.

#### In silico assembly of scRNA/TCR-seq-derived TCR sequences

Receptor sequences were recovered directly from the Cell Ranger V(D)J output using Python. For each clonotype, every cell barcode assigned to it was collected from the single-cell object and matched to the airr_rearrangement.tsv file of the reaction it came from. For every contig belonging to one of those barcodes, the nucleotide sequence was sliced from v_sequence_start to j_sequence_end. This interval begins at the initiation codon of the native leader peptide and ends at the last base of the J segment, so each retrieved sequence is a complete open reading frame covering the variable domain together with its own signal sequence. Identical variable-domain nucleotide sequences within a clonotype were collapsed.

#### HDR template design, synthesis and amplification

Donor templates for orthotopic TCR replacement were designed as described by ^43^. The cassettes encoding the respective super-clone-derived TCRs were ordered as clonal genes in the Amp High Copy vector from Twist Bioscience. Lyophilized plasmids were dissolved in nuclease-free water to 60 ng µL^-1^ for direct amplification and stored at -20 °C.

Linear double-stranded HDR templates were generated by PCR with Herculase II fusion DNA polymerase and the cassette flanking forward and reverse primers, each at 10 µM in the working stock. A master mix of 630 µL PCR-grade water, 180 µL 5x Herculase buffer, 9 µL Herculase II, 36 µL each primer and 9 µL dNTPs was distributed at 99 µL per well across eight wells per construct. Cycling conditions were 95 °C for 3 min; 34 cycles of 95 °C for 30 s, 62 °C for 30 s and 72 °C for 3 min.

Amplification was confirmed on a 1% agarose gel loaded with 1 µL of each reaction in 5 µL 6x TriTrack loading dye alongside a 1 kb ladder and run for 30 min at 120 V in TAE buffer. All constructs yielded the expected product of approximately 2.8-3 kb and all no-template controls were blank.

The seven reactions per construct were pooled and purified with an equal volume of AMPure XP beads (1:1 ratio). Beads were incubated for 5 min at room temperature, collected on a magnetic stand for 3-5 min, washed twice with 200 µL 70% ethanol, air-dried for 3-5 min and eluted in 22 µL 10 mM Tris-HCl pH 8.5, of which 20 µL was recovered. Template concentration was determined on a NanoDrop 1000 blanked with elution buffer and adjusted to 1 mg mL^-1^. Purified templates were stored at -20 °C.

#### CRISPR-Cas9-mediated orthotopic TCR replacement in J-TPR cells

Orthotopic TCR replacement, placing the transgenic TCR under the control of the endogenous *TRAC* promoter while disrupting the endogenous alpha chain, was adapted from the protocol of ^43,44^ to the JTP line. *Trbc*^KO^ JTP cells in exponential growth phase were harvested, washed once in complete medium, counted and resuspended at 2.5 x 10^6^ cells mL^-1^. Aliquots of 200 µL, corresponding to 5 x 10^5^ cells per nucleofection, were distributed into a 96-well V-bottom plate and held at 37 °C. Equal volumes of 80 µM Alt-R tracrRNA and 80 µM Alt-R TRAC crRNA were mixed, heated to 95 °C for 5 min and cooled to room temperature on the bench, yielding a 40 µM guide RNA duplex. Alt-R Cas9 electroporation enhancer was added to the duplex to 20 µM. Alt-R S.p. Cas9 V3 was diluted from its 62 µM stock to 6 µM in PBS immediately before use. An equal volume of 6 µM Cas9 was then added slowly to the guide RNA solution, giving a ribonucleoprotein complex containing approximately 2.9 µM Cas9, 19 µM guide RNA duplex and 20 µM electroporation enhancer. For each sample, 1 µg of purified HDR template and 3 µL of RNP were combined in a well of a 96-well V-bottom plate. Cells were centrifuged at 500 x g for 3 min, the supernatant was discarded and the pellet was resuspended in 20 µL SE buffer prepared by mixing 16.4 µL SE solution with 3.6 µL supplement per sample. The cell suspension was transferred into the plate containing RNP and template, mixed and immediately transferred into a 16-well Nucleocuvette strip. Nucleofection was performed on a Lonza 4D-Nucleofector using program CL-120. Immediately after nucleofection, 80 µL of pre-warmed RPMI SC- was added to each well and cells were rested for 30 min at 37 °C before being transferred into a 96-well flat-bottom plate containing 170 µL antibiotic-free medium supplemented with the DNA-PK inhibitor M3814 (nedisertib) at 10 µM to enhance homology-directed repair. Antibiotics were restored on the following day by addition of RPMI SC+, and cells were expanded into larger wells as density required.

#### Generation of monoclonal TCR-expressing lines

To FACS purified edited populations eight to ten days after nucleofection, expanded cells were centrifuged at 300 x g for 10 min at room temperature, washed in 15 mL cold PBS, resuspended in 14 mL cold sterile-filtered FACS buffer and centrifuged again at 500 x g for 5 min at 4 °C. Cells were stained for 30 min at 4 °C in 100 µL of an antibody mix containing anti-human CD4-Pacific Blue (SK3, 1:200), anti-human CD3-PE (OKT3, 1:50) and anti-mouse (recognizing the murine transgenic TCRs) TCRβ-APC (H57-597, 1:200), washed once and resuspended in 0.5 mL FACS buffer containing 1 mM EDTA. Propidium iodide was added at 1:1000 immediately before sorting.

Single murine TCRβ-positive, CD3-positive, propidium iodide-negative cells were sorted on a MoFlo Astrios EQ into 384-well plates that had been pre-coated with FCS for 1 h at 37 °C before 50 µL RPMI SC+ was added per well. Plates were returned to the incubator and outgrowing clones were expanded and re-screened for homogenous TCRβ surface expression before use in stimulation assays.

#### Restimulation of TCR-engineered J-TPR cells with the CagA peptide library

Since the TCRs were derived from murine T cells, murine MHC-class-I-expressing cells were required to test the reactivity of TCR-expressing JTP lines. Spleens were removed from C57BL/6 mice older than four weeks and processed into a single cell suspension in PBS using a nylon mesh and the plunger of a syringe. After erythrocyte lysis, cells were washed and resuspended in RPMI SC+, counted and adjusted to 2.5 x 10^6^ cells mL^-1^. Monoclonal TCR-engineered JTP lines JTP cells in exponential growth phase were harvested and adjusted to 0.5 x 10^6^ cells mL^-1^. Each well received 2.5 x 10^4^ J-TPR cells and 1.25 x 10^5^ splenocytes, an effector-to-APC ratio of 1:5, in a final volume of 200 µL RPMI SC+ in a 96-well round-bottom plate. The 200 µL RPMI SC+ were supplemented with one of the 20 peptide pools diluted 1:200 from the 0.2 mg mL^-1^ stocks, giving a final concentration of 1 µg mL^-1^ for each individual peptide, equivalent to approximately 0.6 µM for a 15-mer, and 0.5% (v/v) DMSO in the culture. Negative control samples received DMSO only (vehicle) at the same final concentration as the peptide wells and positive control samples received PMA (0.025 µg mL-1) and ionomycin (1 µg mL-1). Plates were incubated for 24 h at 37 °C and 5% CO2 before acquisition. After co-culture, cells were transferred into a 96-well V-bottom plate, centrifuged at 500 x g for 3 min, washed once in FACS buffer and resuspended in 100 uL FACS buffer. Samples were acquired on a CytoFLEX S using the KO525 channel (405 nm laser with a 525/40 filter) to measure NF-kB-driven eCFP expression. JTP cells were separated from splenocytes by forward and side scatter and fluorescent signal generated by anti-human CD45-APC (1:200). For each well, the frequency of eCFP+ cells was determined against the vehicle control of the JTP line. A pool was scored as reactive when the normalized reporter-positive frequency exceeded the mean plus three standard deviations of the vehicle wells. Challenge of the sub-15-mer epitope candidates as individual peptides to confirm reactivity was performed analogously.

### QUANTIFICATION AND STATISTICAL ANALYSIS

#### Imaging and histological quantification

Whole-slide images were acquired at 20× magnification using the Aperio AT2 Digital Whole Slide Scanning System (Leica) at the MIH, TUM. Stomach, small intestinal, and colonic tissue sections were analyzed in a blinded manner by one or two independent investigators using Aperio ImageScope software (Leica BioSystems). The areas of gastric glands, small intestinal crypt/villus units, or colonic crypts were measured and positively stained cells per mm² were counted.

#### 16S bioinformatic analysis

16S rRNA gene amplicon sequencing reads (FASTQ) were processed with the Namco platform (https://exbio.wzw.tum.de/namco/, v1.1) using its DADA2-based workflow for quality control, denoising, and chimera removal to generate amplicon sequencing variants (ASVs). Sequencing depth was normalized to 10,000 reads per sample using the platform’s built-in normalization strategy, and a 0.1% relative-abundance filter was applied. Taxonomy was assigned against the SILVA reference database (v138). Effective Shannon entropy (α-diversity) was computed in Namco. Group comparisons were performed in GraphPad Prism (v10), as described under the STAR Methods section **Statistics**.

β-diversity was analyzed in R (v4.3.2). Bray-Curtis dissimilarity matrices (QIIME 2 artifacts) were imported with qiime2R (read_qza) and processed with tidyverse. Non-metric multidimensional scaling (NMDS) was computed from the Bray-Curtis dissimilarity matrix with vegan (v2.6-6.1; metaMDS) using a fixed random seed; the stress value is reported for each ordination. Differences in community composition between infection groups were tested by pairwise PERMANOVA (pairwiseAdonis, pairwise.adonis2), stratified by genotype (strata = Genotype) with 10,000 permutations. NMDS ordinations were visualized with ggplot2 and ggsci (NPG palette), showing individual samples, group centroids, and 95% confidence ellipses, with marginal density distributions added via ggExtra (ggMarginal).

The 16S rRNA gene amplicon sequencing data generated in this study have been deposited in the European Nucleotide Archive (ENA) under project accession number PRJEB130540, and the associated analysis code has been deposited on Zenodo under DOI 10.5281/zenodo.24494171. Both datasets will be made publicly available upon publication.

#### Single-cell RNA and TCR analysis

Gene expression reads were aligned and quantified using Cell Ranger count, and V(D)J reads were assembled and annotated using Cell Ranger vdj (Cell Ranger v7.0.0, v7.1.0 and v8.0.1), with the mouse references refdata-gex-mm10-2020-A (GRCm38) and refdata-gex-GRCm39-2024-A (GRCm39), and the V(D)J references refdata-cellranger-vdj-GRCm38-alts-ensembl-5.0.0 and refdata-cellranger-vdj-GRCm38-alts-ensembl-7.0.0. Preprocessing (L. Hafner) was performed using Scanpy v1.11.1 (AnnData v0.11.4). Downstream analysis of the primary cohort (M. R. A. Koch) was performed using Scanpy v1.11.1, whereas downstream analysis of the secondary cohort (V. Engelsberger) used Scanpy v1.11.5. Hashtag oligonucleotides (HTO) were used for sample demultiplexing. Mice were demultiplexed using HashSolo, whereas IEL/LPL and MLN/PP samples were assigned based on HTO count thresholds. Ambiguously assigned cells were excluded. After merging libraries, cells with ≥ 20% of UMI counts derived from mitochondrial genes (gene symbols starting with ’mt-’) were considered damaged or dying and removed. In addition, cells with fewer than 300 detected genes were excluded from the secondary cohort. For the primary cohort, cells with fewer than 200 or more than 5,000 detected genes or more than 20,000 UMI counts were removed. Genes detected in fewer than three cells were removed. These filtering steps removed 103 of 25,334 cells from the primary cohort and 114 of 48,180 cells from the secondary cohort. Doublets were excluded based on HTO assignment; Scrublet doublet scores were calculated but were not used for filtering. In the secondary cohort, two uninfected mice (0 CFUs detected; 3M_D_1 and 6M_D_3) were excluded from downstream analyses. Counts were subsequently normalized and log-transformed.

Cell types were annotated using CellTypist v1.6.3 (Adult_Mouse_Gut model, v2, majority voting) and manually refined for CD4+, CD8+, and double-positive T cells based on canonical markers; non-T cells were excluded. The final datasets comprised 47,993 cells and 22,110 genes in the secondary cohort and 25,231 cells and 20,365 genes in the primary cohort.

Because samples from different time points were partially processed as separate experimental batches (primary cohort: 12 weeks; secondary cohort: 12 weeks; secondary cohort: 4- & 24 weeks), potential batch effects between time points cannot be fully excluded. Where applicable, analyses were therefore normalized to internal controls within each time point to minimize the impact of technical variation.

TCR analyses were performed using Scirpy v0.22.5. Only cells with at least one productive TCR chain were retained for TCR analysis. Clonotypes were defined by identical CDR3 nucleotide sequences of productive TCR chains. Clonotype frequencies were linked to transcriptional state and CagA-pMHC multimer specificity to quantify clonal expansion of CagA-specific T cells.

For the 4- and 24-week sorts, CagA-pMHC multimer staining was performed, and pMHC multimer^+^ cells were labeled as CagA-specific. For clonotypes with a clone size ≥ 4, CagA specificity was propagated to all cells within the clonotypes when at least one cell was pMHC multimer^+^. This propagation was applied because cells belonging to the same clonotype share the same TCR specificity, whereas pMHC multimer detection is subject to dropout.

For the 12-week experiments, for which pMHC multimer staining was not performed, CagA-specific clonotypes were identified among expanded clones. Across all time points, the CagA specificity of individual TCRs was functionally validated using a Jurkat reporter assay as described, and clonotypes were included or excluded based on their reactivity to the CagA epitope H2-Db:VGVTNGVSHL. CD4^+^ T cells that were positive for pMHC multimer labeling were excluded, thereby restricting the CagA-specific population to CD8^+^ T cells.

For T cell signature scores, *p*-values were calculated at the cell level rather than from per-mouse median scores and are therefore reported descriptively. This approach was used because pMHC multimer+ cells represent rare, antigen-specific events and the number of mice available for scRNA/TCR-seq analysis was limited.

Parts of the scRNA/TCR-seq data-analysis code were developed with the assistance of the generative AI tool Claude (Anthropic). All AI-assisted code was reviewed, tested, and validated by the authors, who take full responsibility for its correctness and the resulting analyses. The scRNA/TCR-seq data generated in this study will be deposited in the Gene Expression Omnibus, and the analysis code will be deposited in Zenodo; both will be made publicly available upon publication. All other data supporting the findings of this study are available from the corresponding author upon reasonable request.

#### Statistics

Statistical analysis was performed with GraphPad Prism (v10). Normality assessments by the Shapiro-Wilk test guided test selection, so that comparisons between two groups were evaluated with either an unpaired Welch’s t-test (Gaussian distribution) or a Mann-Whitney U test (non-Gaussian distribution). For comparisons across more than two groups, one-way ANOVA followed by Tukey’s multiple-comparisons test was applied when data were normally distributed; otherwise, Kruskal-Wallis testing followed by Dunn’s multiple-comparisons test was used. Correlations (r^2^) were measured by linear regression analysis (reported as R^2^ and *p*). *p* < 0.05 was considered statistically significant. Multiple comparisons were corrected intrinsically using Tukeýs or Dunńs tests (GraphPad Prism), and single-cell analyses used the Benjamini-Hochberg correction. The used tests, definition of center, and dispersion measures are indicated in the figure legends (bars indicate the median unless otherwise stated). Statistical tests, group sizes (n representing individual mice or human patients unless otherwise stated), and significance thresholds (*p* < 0.05, *p* < 0.01, *p* < 0.001, *p* < 0.0001) are reported in the corresponding figure legends. Statistics for single-cell RNA/TCR sequencing and 16S rRNA microbiome analyses were performed in Python or R, respectively, as described in the respective STAR Method sections.

