## Supplementary information for "Dissemination of CagA-specific CD8^+^ T cells from the stomach to the gut mucosa promotes *H. pylori*-associated colorectal carcinogenesis"

### Supplementary Figures

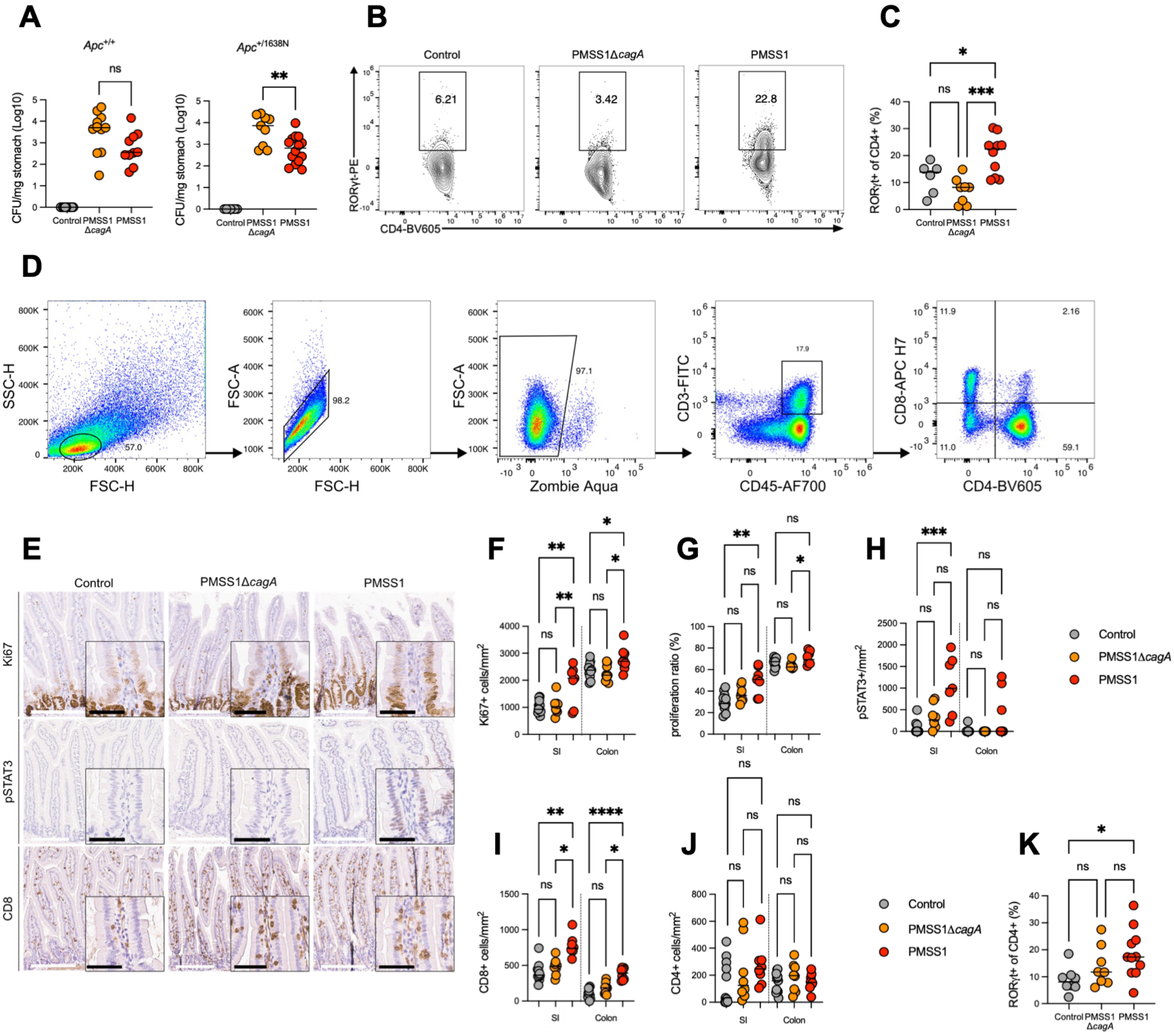

**Suppl. Figure 1. *Hp* infection induces intestinal inflammation in $Apc^{+/+}$ mice in a CagA-dependent manner**, related to Figure 1.

(A) *Hp* PMSS1 and PMSS1*ΔcagA* colony-forming units (CFU) per mg stomach mass of $Apc^{+/+}$ and $Apc^{+/1638N}$ mice at 24 weeks p.i. Wild-type littermates ($Apc^{+/+}$) were included in the experimental setup shown in Figure 1A.

(B and C) Representative plots (B) and frequency (C) of $RORγt^+$ cells among $CD4^+$ T cells in the LP of the SI of $Apc^{+/1638N}$ mice.

(D) Flow cytometry gating strategy applied to SI LPL for RORγt and FoxP3 staining.

(E) Representative IHC for Ki67, pSTAT3, and CD8 in the SI of $Apc^{+/+}$ mice, with boxed regions at higher magnification. Scale bars: white, 200 µm; black, 60 µm.

(F, H, I and J) Ki67+ (F), pSTAT3+ (H), $CD8^+$ (I), and $CD4^+$ (J) cells per $mm^2$ in SI and colonic epithelium of $Apc^{+/+}$ mice.

(G) Ki67+ proliferation index (%) in SI and colon of *Apc*+/+ mice.

(K) Frequency of $RORγt^+$ cells among $CD4^+$ T cells in the LP of the SI of $Apc^{+/+}$ mice.

Mice were analyzed at 24 weeks p.i. in control, PMSS1-, and PMSS1Δ*cagA*-infected groups. Each symbol represents one mouse; bars indicate the median. *p*-values were calculated by one-way ANOVA with Tukey’s multiple comparisons test (C, E, and J), Kruskal-Wallis test with Dunn’s multiple comparisons test (F-I), or Welch’s t test (A). $p < 0.05$, $p < 0.01$, $p < 0.001$, *** $p < 0.0001$; ns, not significant, $p > 0.05$. n = 6–12 mice per group from four independent experiments.

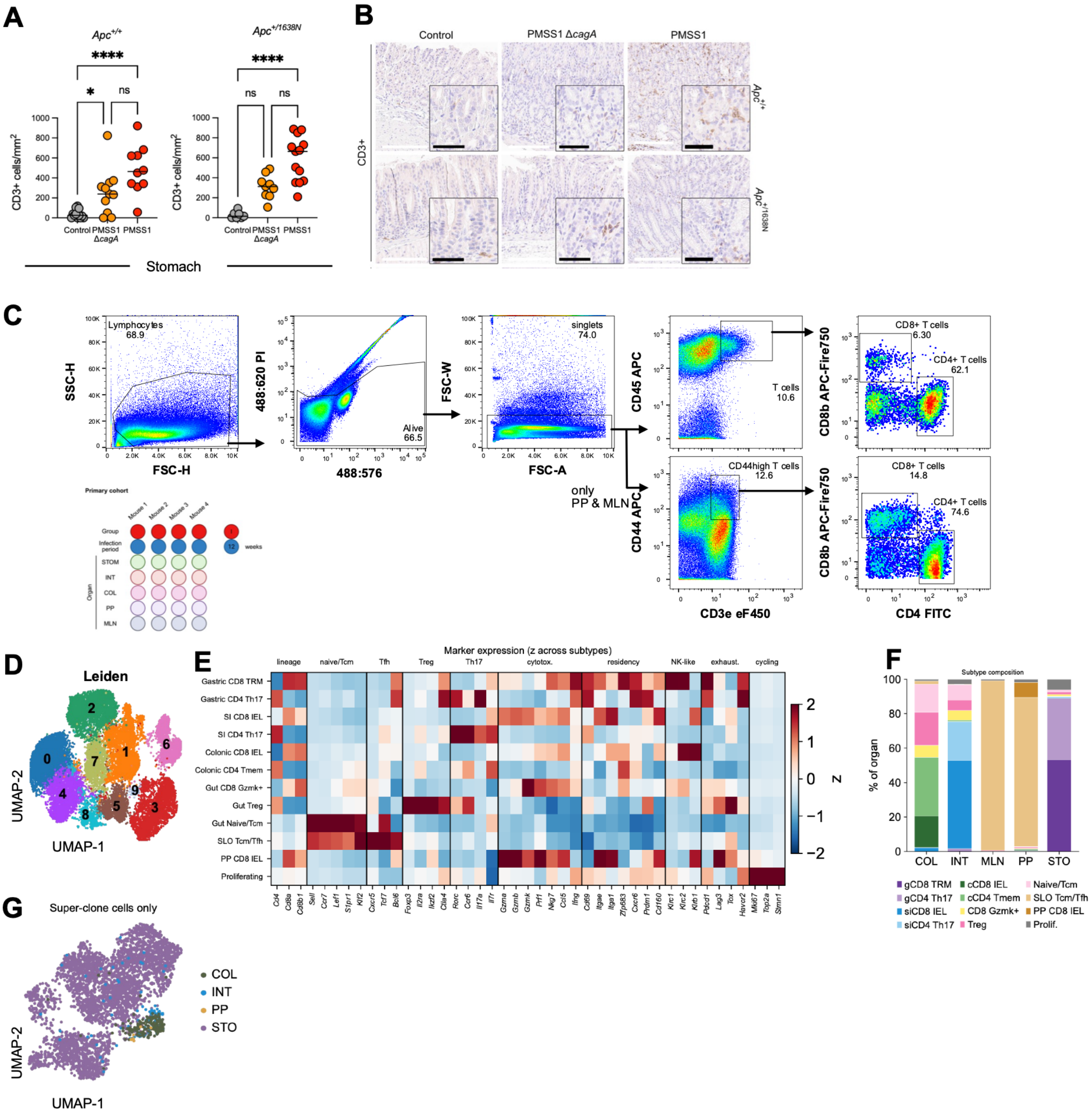

**Suppl. Figure 2. CagA-specific $CD8^+$ T cell clones that dominate the gastric mucosa were also detected in the gut,** related to Figure 3.

(A) $CD3^+$ lymphocytes per $mm^2$ in the stomach of $Apc^{+/+}$ and $Apc^{+/1638N}$ mice in control, PMSS1-, and PMSS1Δ*cagA*-infected groups at 24 weeks p.i.

(B) Representative IHC for CD3 in the stomach of the same groups, with boxed regions at higher magnification. Scale bars: white, 200 µm; black, 60 µm.

(C) Flow cytometry gating strategy for the scRNA/TCR-seq experiment. Lymphocytes and singlets were gated on size (FSC-H versus SSC-H, and FSC-W versus FSC-H), dead cells were excluded with propidium iodide, and $CD4^+$ and $CD8β^+$ T cells were identified within the $CD45^+CD3^+$ population. In the SLOs (PP and MLN), CD44 was used instead of CD45 to enrich for antigen-experienced T cells.

(D) UMAP colored by Leiden cluster.

(E) Heatmap of mean expression (z-scored across subsets) of signature genes, grouped into the marker panels indicated above each block, across the 12 annotated T cell clusters. Per-gene means were computed from log-normalized counts over all cells of a subset, pooled across the four mice and five organs, and z-scored gene-wise across subsets; the color scale is clipped at ±2.

(F) Cluster subtype composition of each organ.

(G) UMAP of super-clones only, colored by organ of origin.

Each symbol represents one mouse; bars indicate the median. *p*-values in (A) were calculated by the Kruskal-Wallis test with Dunn’s multiple comparisons test. $p < 0.05$, *** $p < 0.0001$; ns, not significant, $p > 0.05$. n = 6–12 mice per group from four independent experiments.

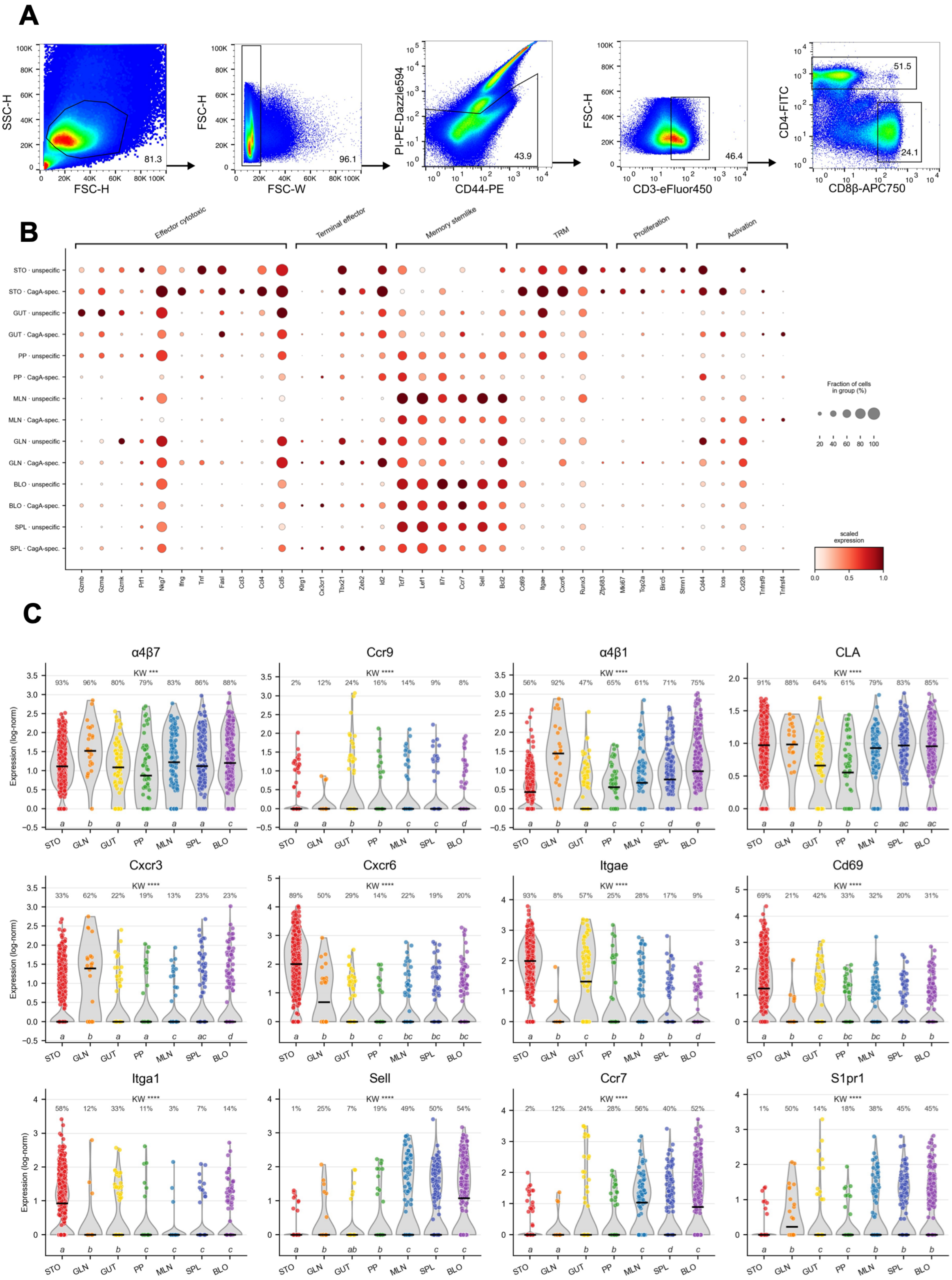

**Suppl. Figure 3. Single-cell transcriptomic landscape of *Hp* CagA-induced $CD8^+$ T cells across time and space**, related to Figure 4.

(A) Flow cytometry gating strategy for the scRNA/TCR-seq experiments. Lymphocytes and singlets were gated on size (FSC-H versus SSC-H, and FSC-W versus FSC-H), followed by live cells (PMHC multimer-PE versus PI-PE-Dazzle594), $CD3^+$ (CD3-eFluor450), $CD4^+$ (CD4-FITC), and $CD8β^+$ (CD8β-APC750).

(B) Dot plot of the $CD8^+$ T cell signature genes used for signature score computation at the 4-week time point. Rows show each compartment (STO, GUT, PP, MLN, GLN, BLO, SPL), split into non-CagA-specific and CagA-specific $CD8^+$ T cells. Dot size indicates the fraction of expressing cells per group; color intensity indicates mean expression scaled per gene to 0-1 (row maximum = 1). Genes are grouped by functional signature (effector cytotoxic, terminal effector, memory stem-like, TRM).

(C) Expression of tissue-homing receptors in CagA-specific $CD8^+$ T cells by compartment of origin (STO, GLN, GUT, PP, MLN, SPL, BLO). Gray violins show the distribution of per-cell log-normalized expression, dots represent individual cells colored by compartment, and the horizontal bar marks the median; percentages above each violin give the fraction of cells with detectable expression (> 0). Compartments were compared per marker by Kruskal-Wallis test with Dunn’s post hoc test and Benjamini-Hochberg correction; pairwise outcomes are summarized as compact letter displays below each violin (groups sharing a letter do not differ at adjusted $p < 0.05$), and the Kruskal-Wallis result is annotated per panel. $p < 0.05$, $p < 0.01$, $p < 0.001$, *** $p < 0.0001$, ns, not significant, $p > 0.05$.

n = 3–4 mice per group and time point.

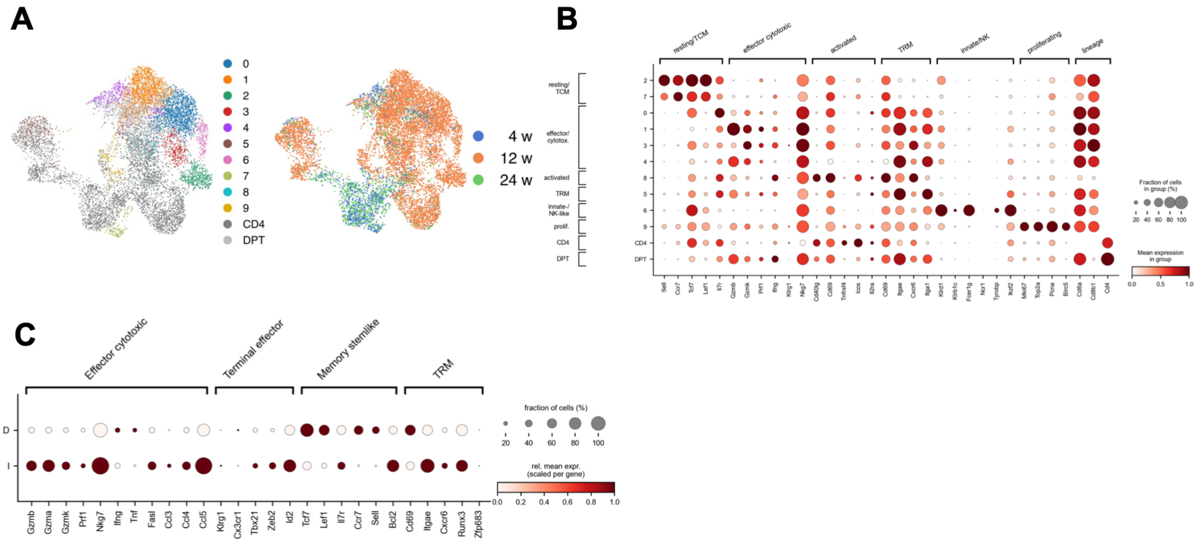

**Suppl. Figure 4. CagA-specific $CD8^+$ T cells reprogram the transcriptomic signature of non-CagA-specific $CD8^+$ T cells**, related to Figure 5.

(A) UMAP of GUT T cells, colored by Leiden cluster and by time point (4, 12, and 24 weeks p.i.).

(B) Dot plot of canonical signature genes across individual Leiden clusters of GUT $CD8^+$ T cells, with clusters grouped by assigned subtype (resting/central memory [TCM], effector cytotoxic, activated, TRM, innate-like/NK-like, and proliferating).

(C) Dot plot of the $CD8^+$ T cell signature genes used for signature score computation in $CD8^+$ T cells at 24 weeks p.i., comparing groups I and D after exclusion of CagA-specific cells. Genes are grouped by functional signature (effector cytotoxic, terminal effector, memory stem-like, TRM).

In (B) and (C), dot size indicates the fraction of expressing cells per cluster or group, and color intensity indicates mean expression scaled per gene to 0-1 (row maximum = 1). n = 3–4 mice per group and time point.

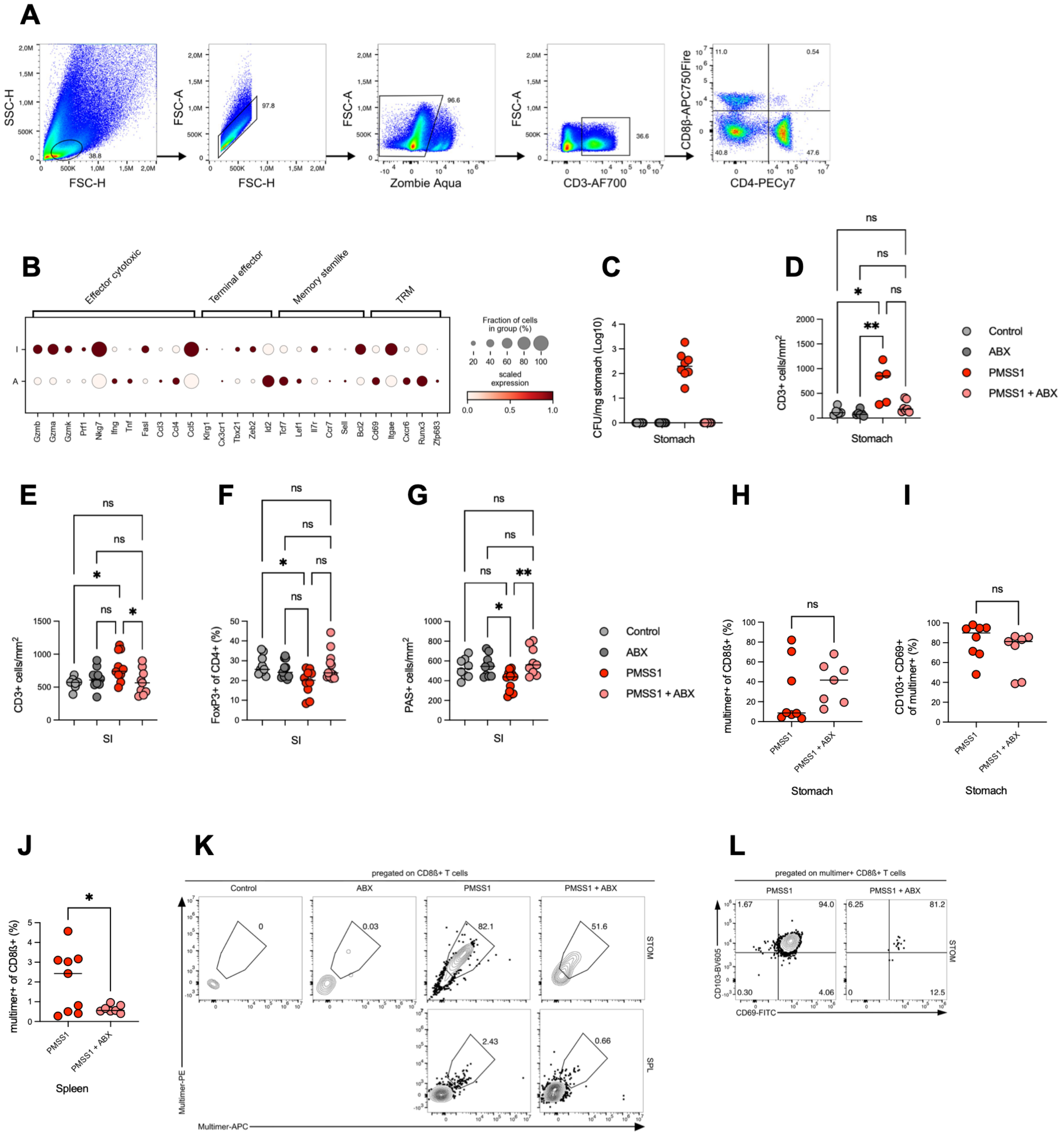

**Suppl. Figure 5. Antibiotic eradication of *Hp* reduces the pro-inflammatory gut phenotype, while CagA-specific $CD8^+$ T cells persist in gut tissues,** related to Figure 6.

(A) Flow cytometry gating strategy applied to combined LPLs and IELs from stomach and SI and to splenocytes for staining of CagA-specific $CD8β^+$ T cells.

(B) Dot plot of the CD8+ T cell signature genes used for signature score computation across all gut $CD8^+$ T cells in groups I and A at 24 weeks p.i. Dot size indicates the fraction of expressing cells per group; color intensity indicates mean expression scaled per gene to 0-1 (row maximum = 1). Values are log-normalized counts. Genes are grouped by functional signature (effector cytotoxic, terminal effector, memory stem-like, TRM).

(C) *Hp* PMSS1 CFU per mg stomach mass.

(D and E) $CD3^+$ lymphocytes per $mm^2$ in the stomach (D) and SI epithelium (E).

(F) Frequency of $FoxP3^+$ cells among $CD4^+$ T cells in the LP of the SI.

(G) PAS+ cells per $mm^2$ in the SI epithelium.

(H) Frequency of pMHC $multimer^+$ cells among $CD8β^+$ T cells in the stomach of the PMSS1 and PMSS1 + ABX groups.

(I) Frequency of $CD103^+CD69^+$ cells among pMHC $multimer^+$ $CD8β^+$ T cells from the stomach of PMSS1 and PMSS1 + ABX mice.

(J) Frequency of pMHC $multimer^+$ cells among $CD8β^+$ T cells in the spleen.

(K and L) Representative flow cytometry of pMHC $multimer^+$ $CD8\beta^+$ T cells from stomach and spleen (K) and of $CD103^+CD69^+$ cells, pregated on pMHC $multimer^+$ $CD8\beta^+$ T cells, from the stomach (L).

Unless indicated otherwise, panels show the control, ABX, PMSS1, and PMSS1 + ABX groups at 16 weeks p.erad. Each symbol represents one mouse; bars indicate the median. *p*-values were calculated by one-way ANOVA with Tukey’s multiple comparisons test (E and G), Kruskal-Wallis test with Dunn’s multiple comparisons test (D and F), Mann-Whitney U test (H-I) or by Welch´s test (J). $p < 0.05$, * $p < 0.01$; ns, not significant, $p > 0.05$. n = 7–14 mice per group from 2–4 independent experiments; scRNA/TCR-seq, n = 4 mice per group.

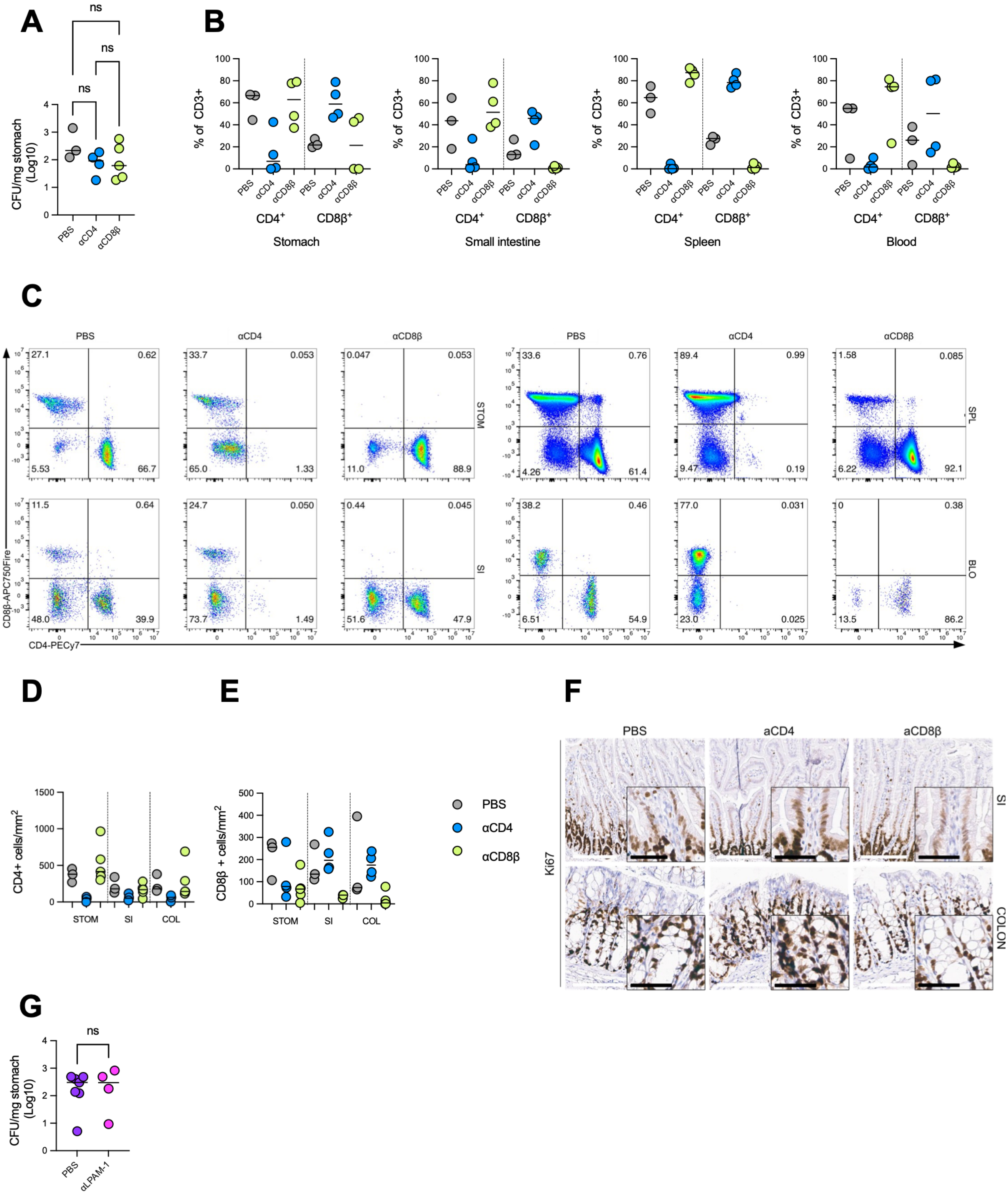

**Suppl. Figure 6. $CD8^+$ T cells are indispensable for CagA+ *Hp*-induced intestinal tumorigenesis**, related to Figure 7.

(A) *Hp* PMSS1 CFU per mg stomach mass of PMSS1-infected $Apc^{+/1638N}$ mice treated with PBS, αCD4, or αCD8β.

(B and C) Frequency (B) and representative plots (C) of $CD4^+$ and $CD8β^+$ T cells among $CD3^+$ T cells in stomach, SI, spleen, and blood; plots in (C) were pregated on single, live $CD3^+$ T cells.

(D and E) $CD4^+$ (D) and $CD8β^+$ (E) cells per $mm^2$ in the stomach, SI, and colonic epithelium.

(F) Representative IHC for Ki67, pSTAT3, CD4, and CD8β in the SI, with boxed regions at higher magnification. Scale bars: white, 200 µm; black, 60 µm.

(G) *Hp* PMSS1 CFU per mg stomach mass of PMSS1-infected mice treated with αLPAM-1.

All mice were PMSS1-infected $Apc^{+/1638N}$ mice analyzed at 24 weeks p.i. Each symbol represents one mouse; bars indicate the median. *p*-values were calculated by one-way ANOVA with Tukey’s multiple comparisons test (A) or Mann-Whitney U test (G). Data in (B), (D), and (E) are shown descriptively; no statistical testing was performed. $p < 0.05$, * $p < 0.01$; ns, not significant, $p > 0.05$. n = 4–6 mice per group from four independent experiments.

### Supplementary Tables

| Primary cohort 12 weeks | | | | | |
|---|---|---|---|---|---|
| **compartment** | **mouse** | **RXN 1** | **RXN 2** | **RXN 3** | **RXN 4** |
| #5 | #1 | STO IEL 1 | INT IEL 1 | COL IEL 1 | PP 1 |
| #5 | #2 | STO IEL 2 | INT IEL 2 | COL IEL 2 | PP 2 |
| #5 | #3 | STO IEL 3 | INT IEL 3 | COL IEL 3 | PP 3 |
| #5 | #4 | STO IEL 4 | INT IEL 4 | COL IEL 4 | PP 4 |
| #6 | #1 | STO LPL 1 | INT LPL 1 | COL LPL 1 | MLN 1 |
| #6 | #2 | STO LPL 2 | INT LPL 2 | COL LPL 2 | MLN 2 |
| #6 | #3 | STO LPL 3 | INT LPL 3 | COL LPL 3 | MLN 3 |
| #6 | #4 | STO LPL 4 | INT LPL 4 | COL LPL 4 | MLN 4 |

| Secondary cohort 12 weeks | | | | | | |
|---|---|---|---|---|---|---|
| | | | **RXN 1 & 5** | **Rxn 2 & 6** | **Rxn 3 & 7** | **Rxn 4 & 8** |
| | #7 | #1 | I-STO-1 | I-STO-2 | I-STO-3 | I-STO-4 |
| | #8 | #1 | I-SIE-1 | I-SIE-2 | I-SIE-3 | I-SIE-4 |
| | #7 | #2 | A-STO-1 | A-STO-2 | A-STO-3 | A-STO-4 |
| | #8 | #2 | U-STO-1 | U-STO-2 | U-STO-4 | U-STO-3 |
| | #7 | #3 | D-STO-1 | D-STO-2 | D-STO-3 | D-STO-4 |
| | #8 | #3 | I-COL-1 | I-COL-2 | I-COL-3 | I-COL-4 |
| | #7 | #4 | A-COL-1 | A-COL-2 | A-COL-3 | A-COL-4 |
| | #8 | #4 | I-CIE-1 | I-CIE-2 | I-CIE-3 | I-CIE-4 |
| #5 | #7 | #1 | D-COL-1 | D-COL-2 | D-COL-3 | D-COL-4 |
| #5 | #8 | #1 | | | | |
| #5 | #7 | #2 | A-INT-1 | A-INT-2 | A-INT-3 | A-INT-4 |
| #5 | #8 | #2 | I-INT-1 | I-INT-2 | I-INT-3 | I-INT-4 |
| #5 | #7 | #3 | D-INT-1 | D-INT-2 | D-INT-3 | D-INT-4 |
| #5 | #8 | #3 | I-IIE-1 | I-IIE-2 | I-IIE-3 | I-IIE-4 |
| #5 | #7 | #4 | | | | ALL SPLEENS |
| #5 | #8 | #4 | U-INT-1 | U-INT-2 | U-INT-3 | U-INT-4 |
| #6 | #7 | #1 | A-PP-4 | A-MLN-4 | A-GLN-4 | A-BLO-4 |
| #6 | #8 | #1 | I-PP-4 | I-MLN-4 | I-GLN-4 | I-BLO-4 |
| #6 | #7 | #2 | A-PP-3 | A-MLN-3 | A-GLN-3 | A-BLO-3 |
| #6 | #8 | #2 | I-PP-3 | I-MLN-3 | I-GLN-3 | I-BLO-3 |
| #6 | #7 | #3 | A-PP-2 | A-MLN-2 | A-GLN-2 | A-BLO-2 |
| #6 | #8 | #3 | I-PP-2 | I-MLN-2 | I-GLN-2 | I-BLO-2 |
| #6 | #7 | #4 | A-PP-1 | A-MLN-1 | A-GLN-1 | A-BLO-1 |
| #6 | #8 | #4 | I-PP-1 | I-MLN-1 | I-GLN-1 | I-BLO-1 |
| | | #1 | | | | U-COL-4 |
| | | #2 | | | U-COL-3 | |

| | | | | |
|---|---|---|---|---|
| | | #3 | | U-COL-2 |
| | | #4 | U-COL-1 | |

| **Secondary cohort 4 and 24 weeks** | | | | | | |
|---|---|---|---|---|---|---|
| | | | **RXN 1 & 5** | **Rxn 2 & 6** | **Rxn 3 & 7** | **Rxn 4 & 8** |
| #1 | #7 | #4 | I-INT-1-1M | I-INT-2-1M | I-INT-3-1M | I-INT-4-1M |
| #1 | #7 | #5 | I-COL-1-1M | I-COL-2-1M | I-COL-3-1M | I-COL-4-1M |
| #1 | #7 | #6 | I-GLN-1-1M | I-GLN-2-1M | I-GLN-3-1M | I-GLN-4-1M |
| #1 | #8 | #4 | D-INT-1-1M | D-INT-2-1M | D-INT-3-1M | D-INT-4-1M |
| #1 | #8 | #5 | D-COL-1-1M | D-COL-2-1M | D-COL-3-1M | D-COL-4-1M |
| #1 | #8 | #6 | I-GLN-1-6M | I-GLN-2-6M | I-GLN-3-6M | I-GLN-4-6M |
| #1 | #9 | #4 | D-STO-1-1M | D-STO-2-1M | D-STO-3-1M | D-STO-4-1M |
| #1 | #9 | #5 | D-STO-1-6M | D-STO-2-6M | D-STO-3-6M | D-STO-4-6M |
| #1 | #9 | #6 | A-GLN-1-6M | A-GLN-2-6M | A-GLN-3-6M | A-GLN-4-6M |
| #2 | #7 | #4 | I-INT-1-6M | I-INT-2-6M | I-INT-3-6M | I-INT-4-6M |
| #2 | #7 | #5 | I-COL-1-6M | I-COL-2-6M | I-COL-3-6M | I-COL-4-6M |
| #2 | #7 | #6 | I-SPL-1-1M | I-SPL-2-1M | I-SPL-3-1M | I-SPL-4-1M |
| #2 | #8 | #4 | A-INT-1-6M | A-INT-2-6M | A-INT-3-6M | A-INT-4-6M |
| #2 | #8 | #5 | A-COL-1-6M | A-COL-2-6M | A-COL-3-6M | A-COL-4-6M |
| #2 | #8 | #6 | I-SPL-1-6M | I-SPL-2-6M | I-SPL-3-6M | I-SPL-4-6M |
| #2 | #9 | #4 | D-INT-1-6M | D-INT-2-6M | D-INT-3-6M | D-INT-4-6M |
| #2 | #9 | #5 | D-COL-1-6M | D-COL-2-6M | D-COL-3-6M | D-COL-4-6M |
| #2 | #9 | #6 | A-SPL-1-6M | A-SPL-2-6M | A-SPL-3-6M | A-SPL-4-6M |
| #3 | #7 | #4 | I-BLO-1-1M | I-BLO-2-1M | I-BLO-3-1M | I-BLO-4-1M |
| #3 | #7 | #5 | I-MLN-1-1M | I-MLN-2-1M | I-MLN-3-1M | I-MLN-4-1M |
| #3 | #7 | #6 | I-PP-1-1M | I-PP-2-1M | I-PP-3-1M | I-PP-4-1M |
| #3 | #8 | #4 | I-BLO-1-6M | I-BLO-2-6M | I-BLO-3-6M | I-BLO-4-6M |
| #3 | #8 | #5 | I-MLN-1-6M | I-MLN-2-6M | I-MLN-3-6M | I-MLN-4-6M |
| #3 | #8 | #6 | I-PP-1-6M | I-PP-2-6M | I-PP-3-6M | I-PP-4-6M |
| #3 | #9 | #4 | A-BLO-1-6M | A-BLO-2-6M | A-BLO-3-6M | A-BLO-4-6M |
| #3 | #9 | #5 | A-MLN-1-6M | A-MLN-2-6M | A-MLN-3-6M | A-MLN-4-6M |
| #3 | #9 | #6 | A-PP-1-6M | A-PP-2-6M | A-PP-3-6M | A-PP-4-6M |
| | #7 | #4 | I-STO-1-1M | I-STO-2-1M | I-STO-3-1M | I-STO-4-1M |
| | #8 | #5 | I-STO-1-6M | I-STO-2-6M | I-STO-3-6M | I-STO-4-6M |
| | #9 | #6 | A-STO-1-6M | A-STO-2-6M | A-STO-3-6M | A-STO-4-6M |

**Suppl. Table 1: Hashtag antibody matrix for organ and experimental group combinations used for scRNA/TCRseq experiments.**

| ID | Sex | Age Group | *H. pylori* status | Type |
|---|---|---|---|---|
| 1 | f | 61-70 | *Hp* neg. | FFPE |
| 2 | f | 51-60 | *Hp* neg. | FFPE |
| 3 | f | 51-60 | *Hp* neg. | FFPE |

| | | | | |
|---|---|---|---|---|
| 4 | f | <50 | *Hp* neg. | FFPE |
| 5 | f | 61-70 | *Hp* neg. | FFPE |
| 6 | f | 51-60 | *Hp* neg. | FFPE |
| 7 | f | 61-70 | *Hp* neg. | FFPE |
| 8 | f | 61-70 | *Hp* neg. | FFPE |
| 9 | f | 51-60 | *Hp* neg. | FFPE |
| 10 | m | 71-80 | *Hp* neg. | FFPE |
| 11 | m | 71-80 | *Hp* neg. | FFPE |
| 12 | f | 51-60 | *Hp* neg. | FFPE |
| 13 | m | 51-60 | *Hp* neg. | FFPE |
| 14 | m | 51-60 | *Hp* neg. | FFPE |
| 15 | m | <50 | *Hp* neg. | FFPE |
| 16 | m | 51-60 | *Hp* neg. | FFPE |
| 17 | m | 51-60 | *Hp* neg. | FFPE |
| 18 | m | 51-60 | *Hp* neg. | FFPE |
| 19 | m | 51-60 | *Hp* neg. | FFPE |
| 20 | m | 71-80 | *Hp* neg. | FFPE |
| 21 | m | 51-60 | *Hp* neg. | FFPE |
| 22 | m | <50 | *Hp* neg. | FFPE |
| 23 | f | 51-60 | *Hp* neg. | FFPE |
| 24 | m | 81-90 | *Hp* neg. | FFPE |
| 25 | f | 71-80 | *Hp* neg. | FFPE |
| 26 | f | 61-70 | *Hp* neg. | FFPE |
| 27 | f | 61-70 | *Hp* neg. | FFPE |
| 28 | f | 71-80 | *Hp* neg. | FFPE |
| 29 | m | 61-70 | *Hp*+ CagA- | FFPE |
| 30 | m | 61-70 | *Hp*+ CagA- | FFPE |
| 31 | m | 71-80 | *Hp*+ CagA- | FFPE |
| 32 | f | 61-70 | *Hp*+ CagA- | FFPE |
| 33 | m | 71-80 | *Hp*+ CagA- | FFPE |
| 34 | f | <50 | *Hp*+ CagA- | FFPE |
| 35 | m | 61-70 | *Hp*+ CagA- | FFPE |
| 36 | f | 51-60 | *Hp*+ CagA- | FFPE |
| 37 | m | 71-80 | *Hp*+ CagA- | FFPE |
| 38 | f | 61-70 | *Hp*+ CagA- | FFPE |
| 39 | f | 81-90 | *Hp*+ CagA- | FFPE |
| 40 | f | 71-80 | *Hp*+ CagA- | FFPE |
| 41 | f | 61-70 | *Hp*+ CagA- | FFPE |
| 42 | m | 51-60 | *Hp*+ CagA- | FFPE |

| | | | | |
|---|---|---|---|---|
| 43 | f | 81-90 | *Hp*+ CagA- | FFPE |
| 44 | m | 51-60 | *Hp*+ CagA+ | FFPE |
| 45 | m | 71-80 | *Hp*+ CagA+ | FFPE |
| 46 | f | 61-70 | *Hp*+ CagA+ | FFPE |
| 47 | f | 71-80 | *Hp*+ CagA+ | FFPE |
| 48 | f | 71-80 | *Hp*+ CagA+ | FFPE |
| 49 | f | 81-90 | *Hp*+ CagA+ | FFPE |
| 50 | f | 61-70 | *Hp*+ CagA+ | FFPE |
| 51 | m | 51-60 | *Hp*+ CagA+ | FFPE |
| 52 | f | 61-70 | *Hp*+ CagA+ | FFPE |
| 53 | m | 51-60 | *Hp*+ CagA+ | FFPE |
| 54 | m | 81-90 | *Hp*+ CagA+ | FFPE |
| 55 | f | 71-80 | *Hp*+ CagA+ | FFPE |
| 56 | f | 71-80 | *Hp*+ CagA+ | FFPE |
| 57 | f | 61-70 | *Hp*+ CagA+ | FFPE |
| 58 | f | <50 | *Hp*+ CagA+ | FFPE |
| 59 | m | 61-70 | *Hp*+ CagA+ | FFPE |
| 60 | f | 61-70 | *Hp*+ CagA+ | FFPE |
| 61 | m | <50 | *Hp*+ CagA+ | FFPE |
| 62 | f | 51-60 | *Hp*+ CagA+ | FFPE |
| 63 | f | 61-70 | *Hp*+ CagA+ | FFPE |
| 64 | m | 61-70 | *Hp*+ CagA+ | FFPE |
| 65 | m | <50 | *Hp*+ CagA+ | FFPE |
| 66 | m | 71-80 | *Hp*+ CagA+ | FFPE |
| 67 | f | 71-80 | *Hp*+ CagA+ erad. | FFPE |
| 68 | f | 61-70 | *Hp*+ CagA+ erad. | FFPE |
| 69 | f | 71-80 | *Hp*+ CagA+ erad. | FFPE |
| 70 | f | 71-80 | *Hp*+ CagA+ erad. | FFPE |
| 71 | f | 61-70 | *Hp*+ CagA+ erad. | FFPE |
| 72 | f | 61-70 | *Hp*+ CagA+ erad. | FFPE |
| 73 | f | 61-70 | *Hp*+ CagA+ erad. | FFPE |
| 74 | f | 71-80 | *Hp*+ CagA+ erad. | FFPE |
| 75 | f | 71-80 | *Hp*+ CagA+ erad. | FFPE |
| 76 | f | 81-90 | *Hp*+ CagA+ erad. | FFPE |
| 77 | f | 61-70 | *Hp*+ CagA+ erad. | FFPE |
| 78 | f | 51-60 | *Hp*+ CagA+ erad. | FFPE |

**Suppl. Table 2: Characteristics and *Helicobacter pylori* infection status of human colon biopsy samples.**
